# A functional UFMylation system is required for the co-translational quality control and stability of the dengue virus NS1 protein

**DOI:** 10.64898/2026.12.10.772911

**Authors:** Fernando Rodríguez-León, César Pacheco, Sergio Tinajero, Edgar Morales-Ríos, Raymundo Cruz, Juan E. Ludert

## Abstract

Dengue virus (DENV) genome translation is carried out in endoplasmic reticulum (ER)-associated ribosomes, imposing a severe burden that results in translocon-translational stalling. To maintain ER proteostasis upon ribosomal arrest, eukaryotic cells rely on the ER-associated ribosome quality control pathway, a surveillance mechanism governed by the conjugation of ubiquitin-fold modifier 1 (UFM1) to the 60S ribosomal protein L26 (RPL26). UFMylation was recently identified as a proviral factor for *Orthoflaviviruses*; however, specific viral substrates and mechanistic details during DENV infection remain unclear. Here, we demonstrate that DENV infection in human hepatoma HepG2 cells induces RPL26 di-UFMylation at late stages of the replication cycle (72 hpi). Confocal microscopy and in situ proximity ligation assays revealed cytoplasmic and perinuclear interaction between RPL26 and the ER-translocated viral non-structural NS1 protein, but not with cytosolic NS3. siRNA-mediated knockdown of RLP26, UFL1 and UFSP-2 significantly reduced intracellular NS1 levels, NS1 secretion, and infectious viral progeny in different mammalian cell lines (HepG2, Huh-7 and BHK-21) without altering viral RNA replication or cytosolic NS3 and NS5 levels. Furthermore, recombinant NS1 expression in Huh-7 cells confirmed that NS1 expression alone suffices to trigger cellular UFMylation, and that UFL1 knockdown affects NS1 stability. Finally, infected cells knocked down for UFL1 and treated with bortezomib or bafilomycin A1 showed that UFMylation obstruction diverts NS1 and RPL26 from proteasomal turnover toward lysosomal, but not proteasomal, clearance. Our findings indicate that a dynamic RPL26 UFMylation system protects DENV NS1 from autophagic degradation via ER-phagy and is necessary for a successful viral replication cycle.

**Importance:** Dengue virus (DENV) is a major mosquito-borne pathogen that relies heavily on the host endoplasmic reticulum (ER) to translate its viral polyprotein. This intense biosynthetic load causes ribosomes to stall at the ER membrane, activating a specialized quality control pathway driven by UFMylation, the attachment of the ubiquitin-like modifier UFM1 to the ribosomal protein RPL26. Although UFMylation has been linked to orthoflavivirus propagation, its specific viral targets and mechanism during DENV infection remained unclear. Here, we show that a functional UFMylation system is essential for the co-translational quality control and stability of the viral protein NS1, preventing its degradation and sustaining infectious virus production. By revealing how DENV co-opts host ribosomal quality control to preserve this essential viral factor, our study uncovers a critical host dependency and highlights ER proteostasis pathways as potential targets for host-directed antiviral strategies.

## 1 | Introduction

The genus *Orthoflavivirus* comprises several viruses of clinical and epidemiological relevance due to their emergence and re-emergence in endemic areas, with dengue virus (DENV) being of primary importance. DENV is the etiological agent of dengue fever, which in its clinical manifestation as severe dengue, can be life-threatening (1). Approximately 4 billion people in more than 130 countries in tropical and subtropical regions are at risk of contracting the infection (2, 3).

The DENV genome consists of a positive-sense, single-stranded RNA molecule containing a single open reading frame (ORF). This RNA is translated on endoplasmic reticulum (ER)-associated ribosomes into a precursor polyprotein that is co- and post-translationally cleaved by host and viral proteases to yield ten viral proteins (4, 5). During translation, this polyprotein is co-translationally translocated and integrated into the ER membrane via the Sec61 translocon complex (6, 7), positioning NS1 and most of the E protein on the luminal side, accommodating prM, NS2A, NS2B, NS4A, and NS4B primarily as transmembrane proteins, and leaving the bulk of C along with the entirety of NS3 and NS5 on the cytoplasmic side (5, 8, 9).

It is well documented that DENV infection triggers severe ER stress due to the massive accumulation of viral proteins in the ER lumen, where high synthesis rates and folding challenges frequently lead to translational stalling (10–13). To counteract this proteostatic imbalance, the cell simultaneously activates all three canonical branches of the unfolded protein response (UPR) and mobilizes luminal chaperones, such as BiP/GRP78 and calnexin/calreticulin, to rescue nascent polypeptide folding (10, 14, 15). In the ER of the infected cell, NS1 plays a central, multifunctional role; upon co-translational translocation into the ER lumen, NS1 undergoes N-linked glycosylation mediated by the oligosaccharyltransferase (OST) complex, rapidly homodimerizes, and associates with GRP78 to prevent premature aggregation. Then, NS1 is integrated into viral replication sites as a scaffold protein, participates in virion morphogenesis, and, in addition, is secreted to the extracellular space (16–18).

Because NS1 relies heavily on luminal folding and trafficking through the Sec61 translocon channel, its synthesis creates a critical source of mechanical tension and saturation for the ER quality control machinery (ER-RQC). To preserve ER proteostasis upon ribosomal stalling, eukaryotic cells rely on the ER-RQC pathway, a translational surveillance mechanism tightly governed by UFMylation (19, 20). UFMylation is a post-translational modification (PTM) in which the ubiquitin-fold modifier 1 (UFM1) is covalently conjugated to target substrates via an enzymatic cascade comprising the E1-activating enzyme UBA5, the E2-conjugating enzyme UFC1, and the E3 ligase complex formed by UFL1, UFBP1, and CDK5RAP3, a process dynamically reversed by specific UFM1-specific proteases (21–23).

UFMylation of RPL26 is an integral component of the endoplasmic reticulum (ER)-associated ribosome quality control (ER-RQC) pathway. This surveillance mechanism is triggered when a nascent polypeptide stalls at the Sec61 translocon during co-translational translocation due to mRNA defects or nascent chain misfolding, thereby impeding upstream elongation, precipitating ribosome collisions, inducing ER stress, and potentially triggering apoptosis if left unresolved (19, 20, 24). To resolve this translational arrest, the RQC factor NEMF marks the arrested nascent chain, while the sensing of stalled translocons prompts the assembly of the ER-resident UFM1 E3 ligase complex, comprising UFL1, UFBP1, and CDK5RAP3, which coordinates with the UFM1-charged E2 conjugating enzyme (UFC1∼UFM1) to catalyze the site-specific UFMylation of RPL26 at residues Lys132 and Lys134. Structural remodeling of the E3 complex facilitates its stable engagement with the 60S ribosomal subunit at the translocon interface. Together, these events promote the dissociation of the arrested 60S subunit from the Sec61 channel, enabling the E3 ubiquitin ligase LTN1 to ubiquitinate the aberrant nascent polypeptide for proteasomal degradation while facilitating the recycling of ribosomal components (20, 25–27). Following resolution of the stall, RPL26 is deUFMylated by the specific protease UFSP2 to restore ribosomal homeostasis (21, 22, 27–29).

Recently, UFMylation has been identified as an essential PTM during DENV infection (30, 31). Furthermore, various NS1 interactome analyses have tagged ribosomal protein L26 (RPL26) (32, 33), the primary substrate of the UFMylation cascade (19, 34), and a key component of the ER-RQC pathway (26). In this study, we demonstrate that RPL26 UFMylation represents a critical cellular mechanism required for proper NS1 translation and stability and completion of the viral replicative cycle.

## 2. Results

### 2.1 Dengue virus infection induces RPL26 UFMylation at late stages of infection

To determine whether DENV2 infection induces UFMylation of the 60S ribosomal subunit protein RPL26, infected cells were harvested at 24, 48, and 72 hpi. Mock-infected cells harvested at those same times, plus mock-infected cells treated with anisomycin, were included as positive and negative controls. Results were analyzed by Western blot. Anisomycin is an antibiotic that binds to the 60S peptidyl transferase center A-site to sterically block aminoacyl-tRNA accommodation, arresting translation elongation and causing a ribotoxic stress response (24, 35) (**Supporting Figure 1A–C**). UFMylation of RPL26 occurs at two conserved lysine residues (K132 and K134), giving rise to characteristic electrophoretic mobility shifts corresponding to mono-UFMylated RPL26 [RPL26-UFM1₁ (K134)] and di-UFMylated RPL26 [RPL26-UFM1₂ (K134, K132)] (19, 34). Results show that the basal expression of total RPL26 and free UFM1 remained unchanged during infection, with mono-UFMylated RPL26 levels comparable between groups. In contrast, di-UFMylated RPL26 (K134, K132) accumulated significantly at 72 hpi in infected cells relative to mock untreated cells (**Figure 1A, B**). These results indicate that DENV2 infection triggers the di-UFMylation of RPL26 during late stages of the infection.

**Figure 1.**
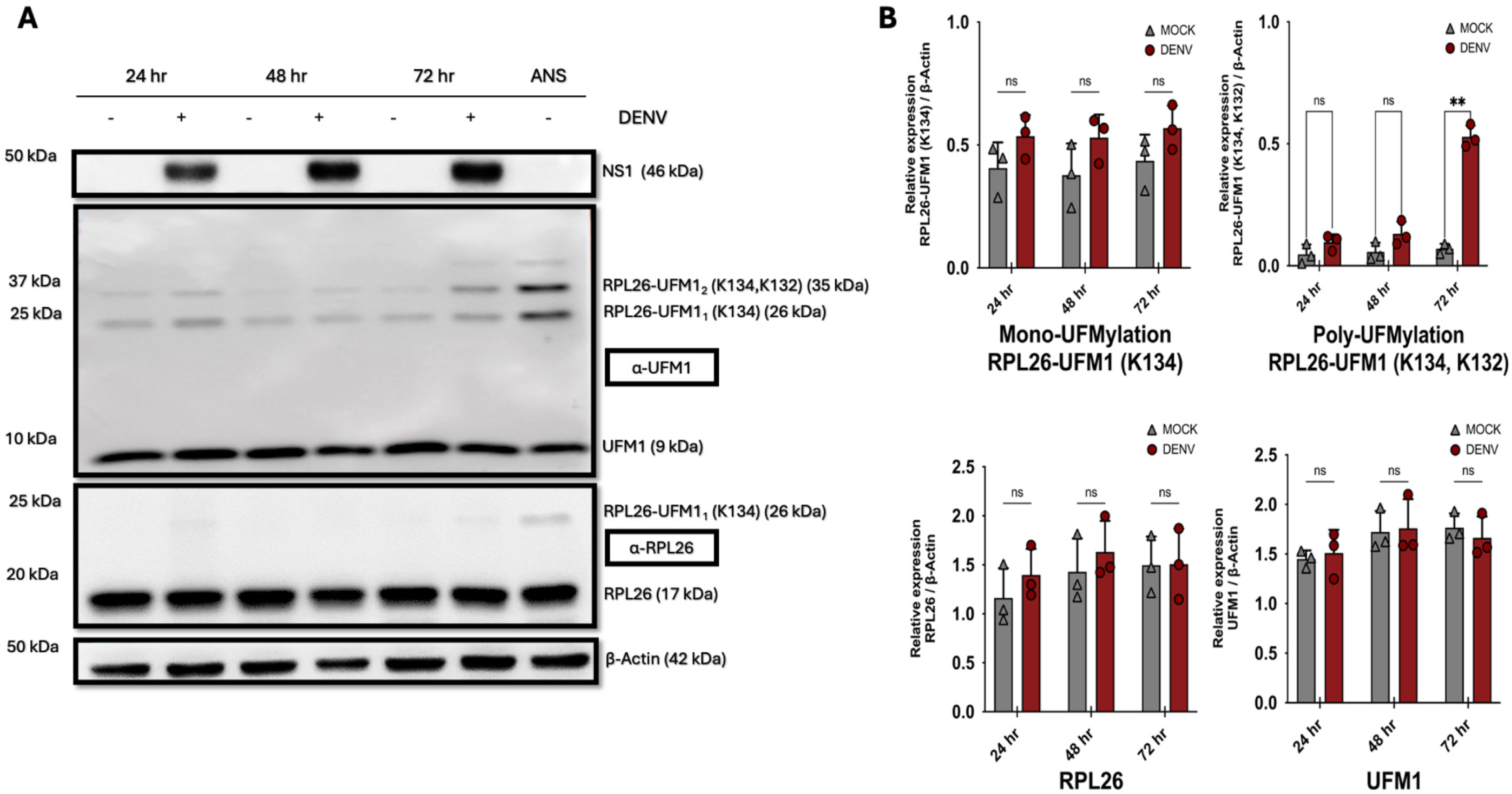
Dengue virus 2 infection induces RPL26 UFMylation at late stages of infection. (A) Immunoblot analysis of HepG2 cell lysates mock- or infected with DENV2 collected at 24, 48, and 72 hpi. Anisomycin (ANS) treated uninfected cells were included as a positive control. NS1 was labelled to confirm infection, and *β*-actin was used as a loading control. Bands indicate free UFM1, total RPL26, and mono- and di-UFMylated RPL26 species. (B) Densitometric quantification normalized to *β* -actin. Data represent mean ± SD (*n* = 3). \*\**p* < 0.01; ns, not significant (two-way ANOVA with Sidak’s multiple comparisons test).

Although the antiviral activity of anisomycin against DENV and ZIKV was previously described by Quintana et al. (2020), we also evaluated this ribotoxic stress response in our cell model. Treatment of DENV-infected HepG2 cells with 100 nM anisomycin at 2 hpi significantly reduced NS1 and NS3 intracellular levels, abolished NS1 secretion, and reduced viral yield, without compromising cell viability (**Supporting Figure 2A–E**) (36). However, while Quintana et al. observed only a partial reduction of viral yield at 48 hpi, our data at 24 hpi reveal near-complete reduction, suggesting peak inhibition before potential drug clearance or viral rebound (27). The anisomycin-induced ribosome collisions and targeted RPL26 ufmylation (ER-RQC) will result in direct arrest of the viral polyprotein synthesis, thus providing a molecular mechanistic explanation for the potent restriction observed (37–39).

### 2.2 NS1 interacts with RPL26 in HepG2 cells infected with DENV2

RPL26 is the principal target of UFMylation (34), and several studies have identified RPL26 as part of the DENV NS1 interactome in mosquito and mammalian cells (32, 32). Therefore, we sought to determine whether NS1 and RPL26 physically interact during infection. Confocal microscopy analysis of DENV2-infected HepG2 cells at 48 hpi, showed that NS1 was predominantly distributed in the cytoplasm and perinuclear region and partially colocalized with RPL26 [Pearson’s correlation coefficient (PCC > 0.6)], whose overall distribution pattern remained unaffected by the infection (**Figure 2A**). In contrast, no significant colocalization was detected between RPL26 and NS3 (PCC ≤ 0.2) (**Figure 2A**).

**Figure 2.**
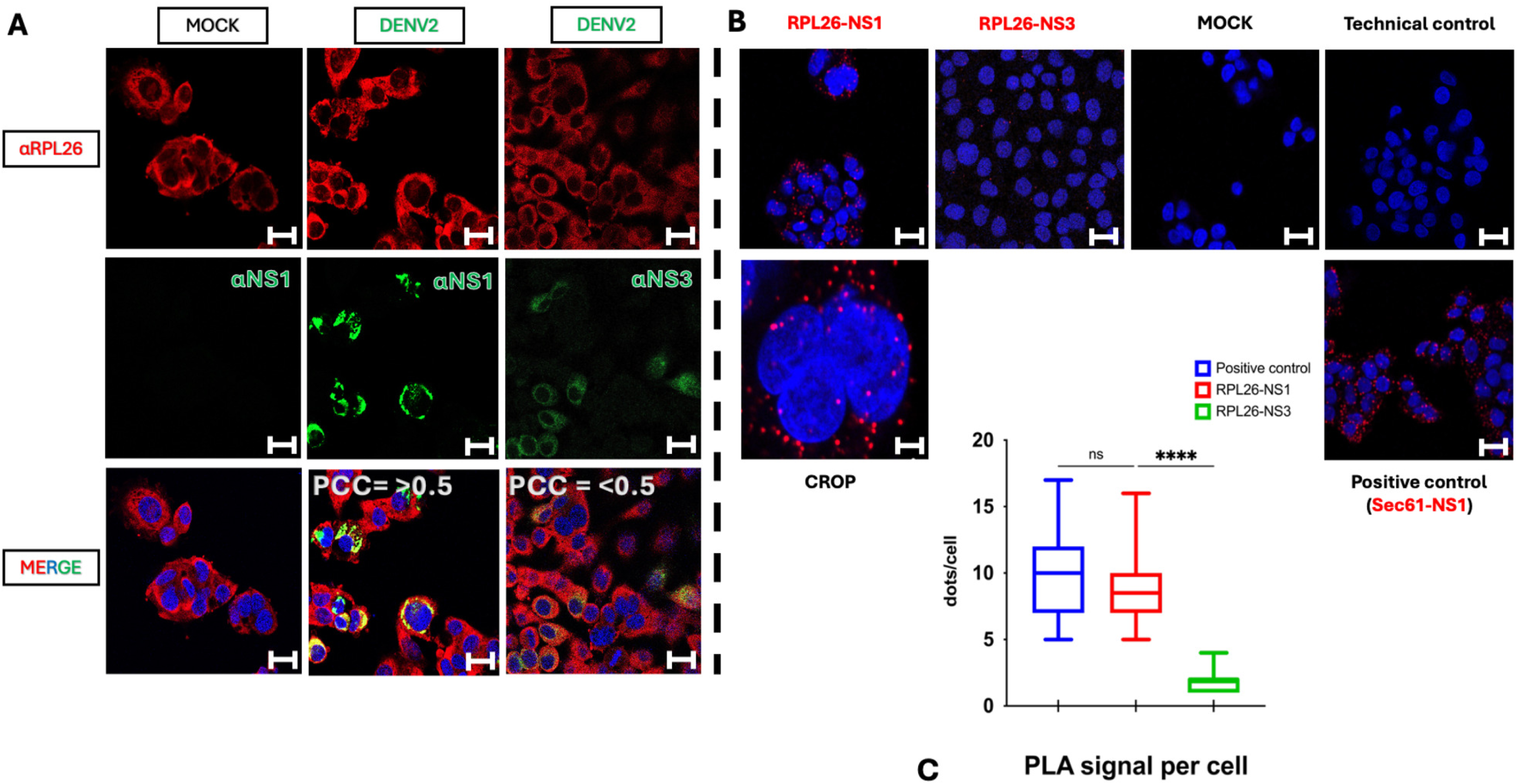
DENV2 NS1 interacts with RPL26. DENV2-infected HepG2 cells were fixed at 48 hpi. (A) Confocal images showing RPL26 (red), viral proteins NS1 or NS3 (green), and cell nuclei (blue). Representative Pearson’s correlation coefficient (PCC) values are indicated (*n*=30 cells per condition in duplicates; scale bars = 20 µm). (B) Proximity ligation assay (PLA), showing RPL26 and NS1 or NS3 proximity foci (red). Controls include mock-infected cells, infected cells with one primary antibody omitted (technical control), and detection of NS1 and Sec61 as a positive control. Magnified crop scale bar = 2 µm. (C) Quantification of PLA signals per cell (*n*≥30 cells per condition in duplicate). Box plots show the median and distribution. \*\*\*\**p* < 0.0001; ns, not significant compared to positive control (one-way ANOVA with Tukey’s test).

To confirm the interaction between RPL26 and NS1, an PLA was performed in infected HepG2 cells fixed at 48 hpi. As a positive control, the interaction between NS1 and Sec61α was also evaluated, as Sec61 is a known component of the NS1 interactome and is part of the translocon ER complex, responsible for DENV polyprotein translocation (33, 40–43). Infected cells in which one primary antibody was omitted, and mock-infected cells were included as negative and technical controls. Robust fluorescent PLA signals were detected in the cytoplasm of infected cells, confirming the close spatial proximity between RPL26 and NS1 (**Figure 2B**). In contrast, for the RPL26–NS3 pair, used as a specificity control, only negligible signals were detected (1–2 foci per cell), which were statistically indistinguishable from background technical controls and contrasted sharply with the prominent punctate pattern observed for the RPL26–NS1 pair (*p* < 0.0001; **Figure 2C**). These results indicate that RPL26 interacts with NS1 in DENV-infected mammalian cells.

### 2.3 RPL26 is required for productive DENV2 infection

RPL26 interacted with NS1, and DENV2 infection did not alter RPL26 total protein levels or its subcellular distribution (**Fig. 1A**; **Fig. 2A**); however, after corroborating the physical interaction between NS1 and RPL26, we next evaluated RPL26’s functional relevance during DENV infection. The ribosomal protein expression was knocked down in HepG2 cells using targeted siRNAs (siRPL26). To achieve this, cells were reverse-transfected with 25 nM siRPL26 or non-targeting control siRNA (siControl). Although ribosomal proteins are fundamentally required for 80S ribosome biogenesis and cellular translation, several ribosomal proteins have previously been silenced without causing cytotoxic collapse, such as RPL18 in Huh-7 cells (32), or even RPL26 and RPL29 in PANC-1 cells (44), without significantly impairing cell viability or global protein translation. At 48 h post-transfection (hpt), Western blot analysis indicated approximately a 92% reduction in RPL26 protein levels relative to control cells (\*\*\**p* < 0.001; **Figure 3A**), while cell viability remained above 80%. (**Figure 3B**). Once silencing conditions were established, RPL26-knockdown (KD) cells were infected at 24 hpt with DENV2 (MOI = 3). At 24 hpi, the effect of RPL26 depletion on infection was determined by evaluating viral protein expression, viral RNA replication, NS1 secretion, and infectious viral progeny yield. Western blot analysis confirmed the efficient knockdown of RPL26 as well as successful viral infection, as demonstrated by the presence of NS1, NS3, and NS5. Notably, intracellular NS1 protein levels significantly decreased by almost 3-fold in RPL26-depleted cells relative to siControl, whereas NS3 and NS5 levels remained unaltered compared to the control (**Figure 3C, D**). Consistently, NS1 secretion was markedly reduced by nearly 2-fold, and infectious viral yield was decreased by approximately one log, while intracellular viral RNA levels remained unaffected by RPL26 silencing (**Figure 3E–G**). To corroborate the relevance of this ribosomal protein during infection, these experiments were replicated in the baby hamster kidney fibroblast cell line BHK-21, another well-established cell model for the study of DENV. We first confirmed the interaction and spatial distribution of NS1 and RPL26, observing a clear partial colocalization in the cytoplasm, with a PCC > 0.6 (**Supporting Figure 3A**). BHK-21 cells were transfected with 25nM siRNA following the same protocol used for HepG2 and knockdown efficiency was evaluated by Western blot and cell viability by MTS (**Supporting Figure 3D**). Although the silencing efficiency in BHK-21 cells was relatively modest (∼45%), the phenotypic outcome was consistent with the results obtained in HepG2 cells; NS1 protein levels were significantly reduced, while NS3 and NS5 levels remained unaffected (**Supporting Figure 3B, C**), NS1 secretion was reduced, and infectious viral yield decreased by approximately 0.8 log (**Supporting Figure 3E, F**). Together, these results confirm RPL26’s functional relevance during DENV infection and strongly suggest a role in NS1 turnover.

**Figure 3.**
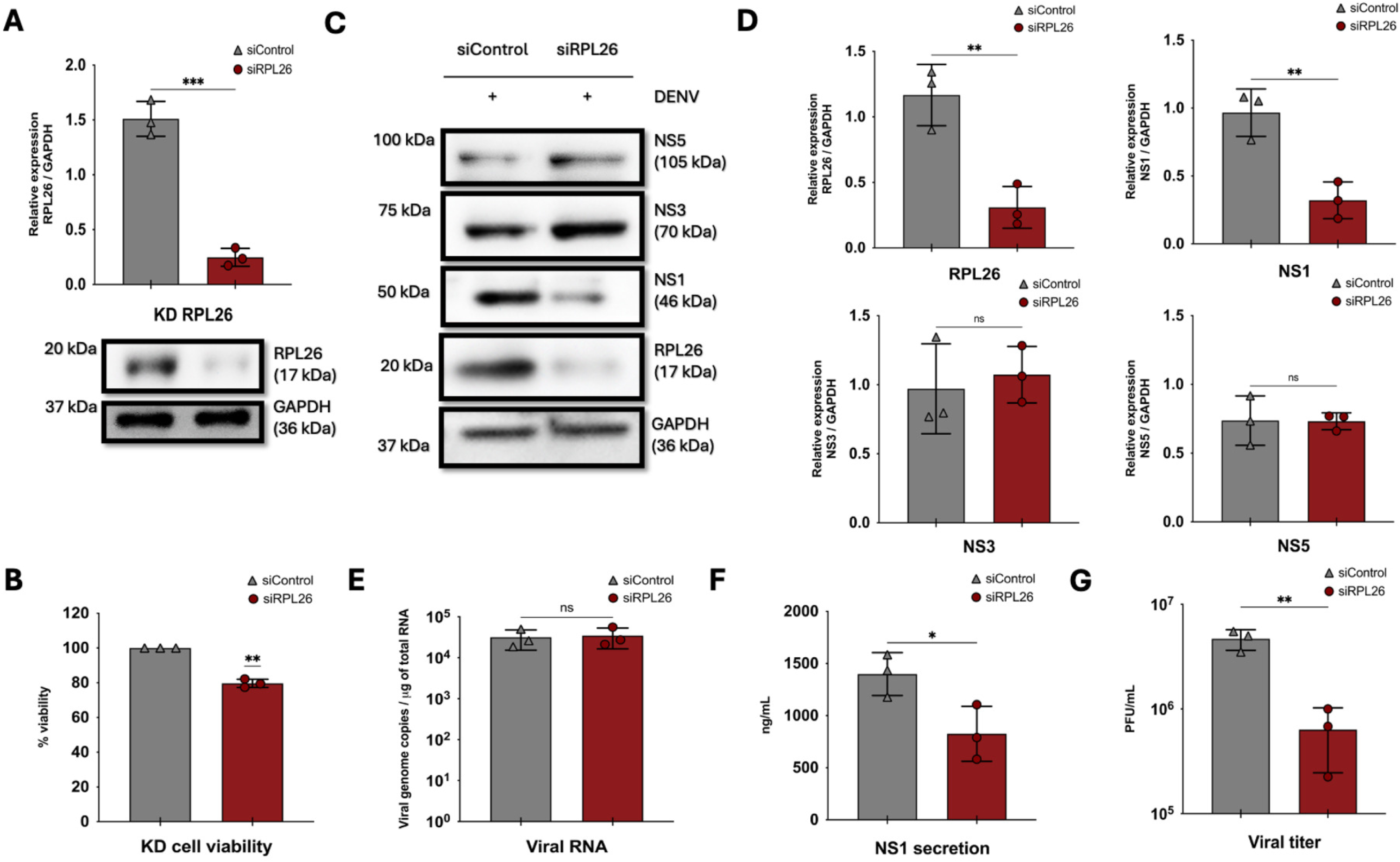
RPL26 depletion impairs DENV2 NS1 expression and infectious virion release. (A) Validation of RPL26 knockdown by immunoblotting and densitometry (normalized to GAPDH) in HepG2 cells transfected with siControl or siRPL26 (25 nM), at 48 hpt. (B) Cell viability at 48 hpt. (C, D) Western blot and densitometric analysis relative to GAPDH of silenced and DENV2-infected cells at 24 hpi, assessing RPL26, NS1, NS3, and NS5 expression levels. (E) Intracellular viral RNA quantified by RT-qPCR (copies/µg total RNA). (F) Secreted NS1 levels measured by ELISA. (G) Infectious viral progeny determined by plaque assay (PFU/mL). Data represent mean ±SD (*n*=3). \**p* < 0.05, \*\**p* < 0.01, \*\*\**p* < 0.001; ns, not significant (two-tailed unpaired *t*-test).

### 2.4 Functional integrity of the UFMylation system is selectively required for DENV2 NS1 expression and viral progeny production

Within the UFMylation pathway, UFL1 is essential because it is the sole ligase responsible for physically recognizing specific substrates, most notably the 60S ribosomal subunit protein RPL26 (34). Therefore, to evaluate the functional relevance of the UFMylation system during DENV2 infection, we depleted UFL1 in HepG2 cells and analyzed its phenotypic impact on viral replication. HepG2 cells were reverse-transfected with 60 nM UFL1-specific siRNA (siUFL1) or non-targeting control siRNA (siControl). At 48 hpt, target knockdown was evaluated by immunoblotting, and cell viability was assessed by MTS. Under these conditions, UFL1 protein levels were reduced by approximately 55% relative to the control, without compromising cell viability (**Figure 4A, B**). To determine whether UFL1 depletion produces a functional outcome similar to RPL26 silencing, cells transfected with siUFL1 were infected with DENV2 (MOI = 3) for 24 h and evaluated across the same viral parameters. Remarkably, UFL1 knockdown fully recapitulated the phenotypic profile observed upon RPL26 depletion (**Figure 4C–G**). Specifically, intracellular NS1 protein levels and NS1 secretion were significantly diminished, accompanied by an approximately 1 log reduction in infectious viral progeny yield (Figure 4C–F). In contrast, neither NS3 nor NS5 protein levels nor viral RNA replication were significantly altered relative to control conditions (**Figure 4C, D, G**).

**Figure 4.**
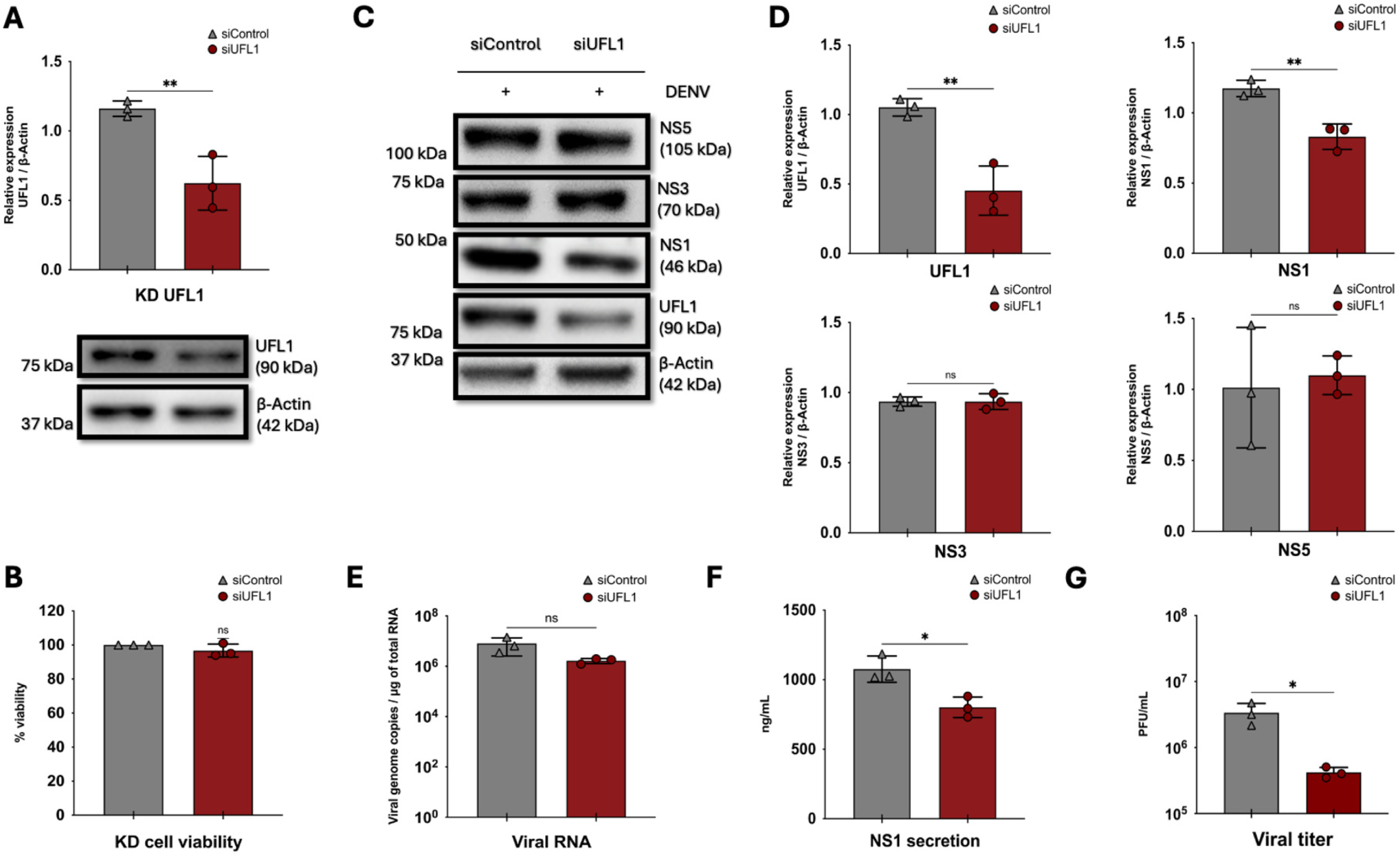
The E3 UFM1 ligase UFL1 is essential for DENV2 NS1 expression and infectious virion production. **(A)** Validation of UFL1 knockdown by immunoblotting and densitometry (normalized to *β*-actin) in HepG2 cells transfected with siControl or siUFL1 (60 nM), at 48 hpt. (B) Cell viability at 48 hpt. (C, D) Western blot and densitometric analysis relative to *β*-actin of silenced and DENV2-infected cells at 24 hpi, evaluating UFL1, NS1, NS3, and NS5 expression levels. (E) Intracellular viral RNA quantified by RT-qPCR (copies/µg total RNA). (F) Secreted NS1 levels measured by ELISA. (G) Infectious viral progeny determined by plaque assay (PFU/mL). Data represent mean ± SD (*n* = 3). \**p* < 0.05, \*\**p* < 0.01; ns, not significant (two-tailed unpaired *t*-test).

Having evaluated the ligase responsible for conjugating UFM1 to its targets, we next studied a protease responsible for deUFMylating modified substrates. We focused on UFM1-specific protease 2 (UFSP2) since it is the primary protease that deUFMylates RPL26 (45). HepG2 cells were reverse-transfected with 50 nM UFSP2-specific siRNA (siUFSP2), and target knockdown along with cell viability were evaluated at 48 hpt (**Figure 5A, B**). An approximate 60–70% reduction in UFSP2 protein levels similarly compromised the DENV2 replicative cycle. Notably, UFSP2 depletion mirrored the phenotype observed with both RPL26 and UFL1 knockdowns; namely, intracellular NS1 levels as well as virus progeny were significantly reduced, whereas NS3 and NS5 levels and viral RNA synthesis remained unaffected Secreted NS1 levels were also reduced, but differences resulted statistically non-significant (**Figure 5C–G**). Together, these results demonstrate that perturbing the reversibility of the UFMylation cycle recapitulates the selective defect in NS1 levels, without affecting NS3 and NS5, and indicating that a steady-state UFMylation turnover is required for DENV2 infection.

**Figure 5.**
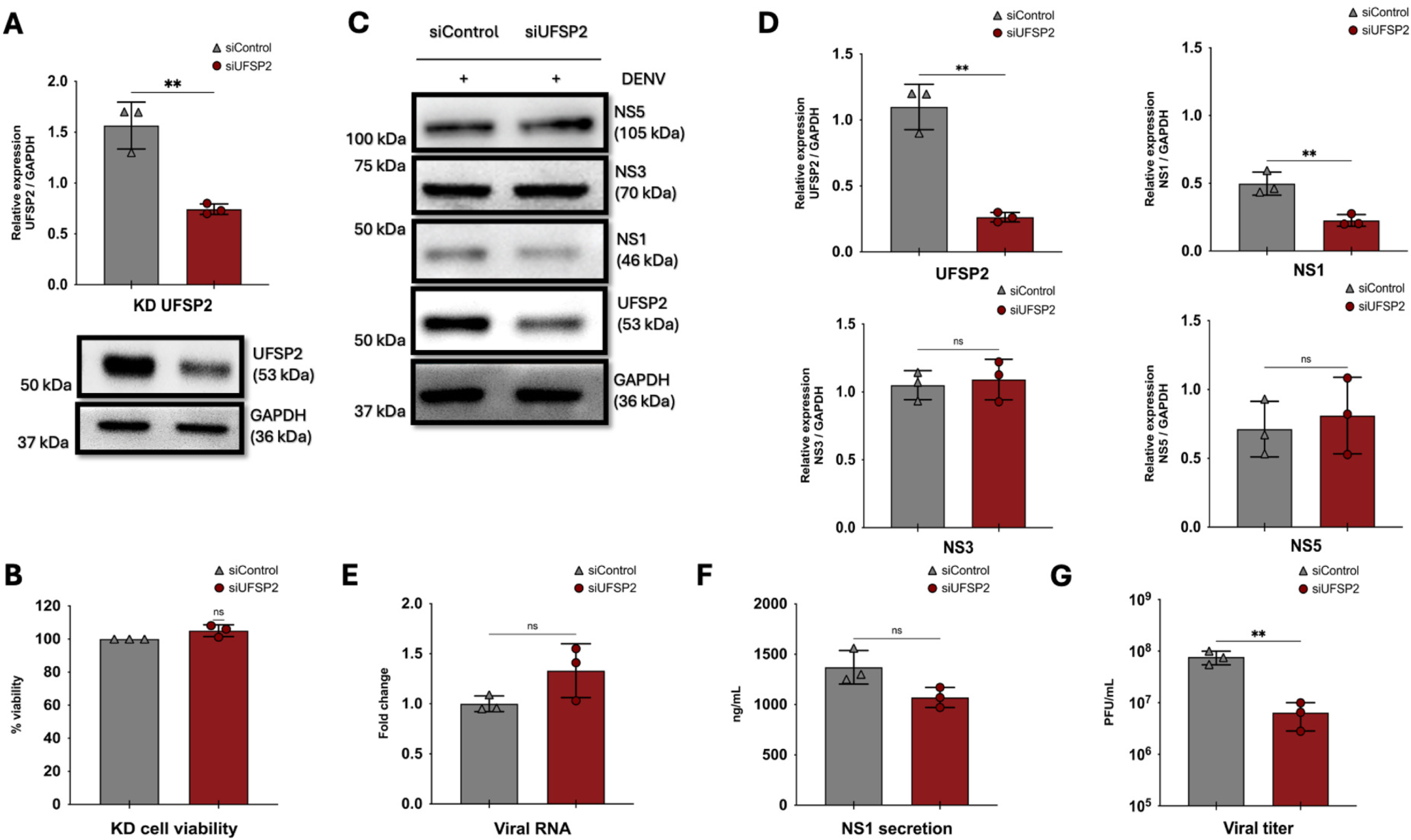
The UFM1-specific protease UFSP2 is required for DENV2 NS1 expression and infectious progeny production. (A) Validation of UFSP2 knockdown by immunoblotting and densitometry (normalized to GAPDH) in HepG2 cells transfected with siControl or siUFSP2 (50 nM), at 48 hpt. (B) Cell viability at 48 hpt. (C, D) Western blot and densitometric analysis relative to GAPDH of lysates from silenced and DENV2-infected cells at 24 hpi, evaluating UFSP2, NS1, NS3, and NS5 expression levels. (E) Intracellular viral RNA quantified by RT-qPCR (fold change relative to siControl, normalized to GAPDH). (F) Secreted NS1 levels measured by ELISA. (G) Infectious viral progeny determined by plaque assay (PFU/mL). Data represent mean ±SD (*n*=3). \*\**p* < 0.01; ns, not significant (two-tailed unpaired *t*-test).

### 2.5 UFL1 knockdown differentially affects viral polyprotein regions, selectively impairing NS1 accumulation in Huh-7 cells

To verify that the UFMylation machinery selectively impacts DENV2 NS1 levels independently of virus replication, ectopic expression assays using recombinant plasmids were carried out. We employed a DENV2 NS1 plasmid (pNS1) that included the C-terminal transmembrane domain of the envelope (E) protein, required for proper translocation of NS1 into the ER (46, 47). As controls, a plasmid encoding the protease complex NS2B3 (pNS2B3), and a GFP-expressing plasmid were transfected in parallel. However, as previously reported (48, 49), the use of HepG2 cells resulted in very low transfection efficiencies (≤5%) in our hands. Therefore, we performed these experiments in Huh-7 cells, which showed better transfection efficiency (≤18%) (**Supporting Figure 4A, B**). Silencing of UFL1 in Huh-7 cells resulted in a reduction of approximately 70% in protein levels, without compromising cell viability (**Figure 6A, B**). In agreement with the results obtained in HepG2 cells, silencing UFL1 expression in DENV-infected Huh-7 cells harvested at 24hpi resulted in reduced intracellular NS1 levels, while NS3 expression remained unaltered (**Figure 6C, D**). Huh-7 cells were transfected with 1 µg of either pNS1 or pNS2B3 at 24 h post-siRNA transfection (siControl or siUFL1) using standard procedures, and viral protein accumulation was assessed 24h later by immunoblotting. Consistent with the results obtained in infected cells, NS1 levels were significantly reduced (*p* < 0.01) in the transfected, UFL1-silenced cells; yet a slight reduction in NS3 levels was also apparent (**Figure 6E**), although the reduction in NS3 levels did not reach statistical significance (p>0.05) (**Figure 6F**).

**Figure 6.**
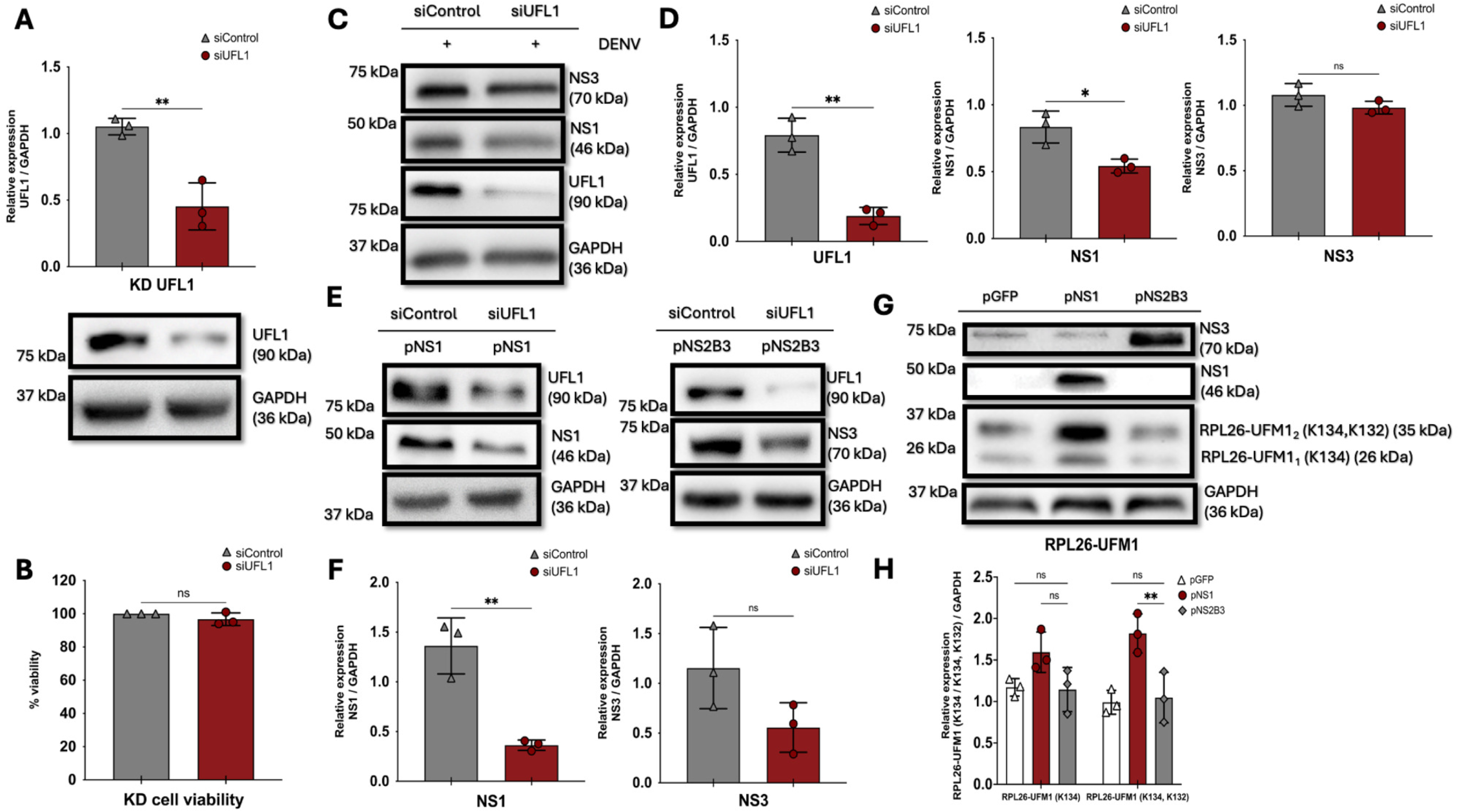
Recombinant NS1 expression levels are reduced in Huh-7 cells silenced for UFL1 and induces UFMylation of RLP26. (A) Validation of UFL1 knockdown by immunoblotting and densitometry (normalized to GAPDH) in Huh-7 cells transfected with siControl or siUFL1 (60 nM), at 48 hpt. (B) Cell viability at 48 hpt. (C, D) Western blot and densitometry relative to GAPDH of silenced and DENV2-infected cells at 24 hpi, assessing UFL1, NS1, and NS3 levels. (E, F) Immunoblot and densitometric analysis of UFL1-depleted cells transfected with pNS1 or pNS2B3 plasmids at 24 hpt. (G, H) Western blot and densitometric quantification of mono- and di-UFMylated RPL26 in cells transfected with pGFP, pNS1, or pNS2B3. GAPDH served as a loading control. Data represent mean ±SD (*n*=3). \**p* < 0.05, \*\**p* < 0.01; ns, not significant (two-tailed unpaired *t*-test for A–F; one-way ANOVA with Dunnett’s test for H).

Finally, we investigated whether the expression of NS1 per se is sufficient to trigger cellular UFMylation. To test this hypothesis, Huh-7 cells were transfected with pNS1 or pNS2B3, and the profile of UFM1-conjugated proteins was evaluated (**Figure 6G**). Expression of pNS1 led to a marked induction of UFM1 conjugates corresponding to the electrophoretic mobility of UFMylated RPL26, whereas cells expressing the viral protease complex pNS2B3 displayed conjugate levels comparable to mock-transfected controls. Densitometric quantification confirmed that this increase in UFM1 conjugates was statistically significant only in pNS1-expressing cells (**Figure 6H**). Taken together, these findings demonstrate a reciprocal and selective functional coupling between the host UFMylation system and the viral protein NS1 even in the absence of virus replication.

### 2.6 UFMylation deficiency promotes autophagic degradation of DENV NS1 during viral infection

Given that NS1 turnover is significantly affected after obstruction of the UFMylation pathway, we next sought to define the proteolytic pathway responsible for the downregulation of NS1 levels in infected cells silenced for UFL1. To this aim, cells were first treated with bortezomib to inhibit the ubiquitin-proteasome system (UPS) Bortezomib impairs the clearance of polyubiquitinated proteins processed via the UPS, including misfolded endoplasmic reticulum proteins retrotranslocated via ERAD (50, 51). UFL1-depleted HepG2 cells were infected with DENV2 (MOI = 3) at 24 hpt, and at 24 hpi, treated with a short pulse of 50 nM bortezomib for 6 h. These experimental conditions were used to selectively evaluate NS1 turnover while avoiding confounding antiviral effects due to prolonged proteasome inhibition (52–56). Untreated cells, as well as cells transfected with either non-targeting control siRNA (siControl) or UFL1-targeting siRNA (siUFL1), treated with vehicle alone (0.05% DMSO) were included as controls. Bortezomib treatment efficacy was assessed by monitoring the upregulation of heat shock protein 70 (Hsp70), a canonical marker induced following proteasome blockade (57). Immunoblot analysis revealed that bortezomib treatment failed to rescue NS1 protein levels; on the contrary, following drug treatment, NS1 levels were further reduced compared to the vehicle-treated control (siUFL1 + DENV2 + DMSO) (**Figure 7A, B; Supporting Figure 5A**).

**Figure 7.**
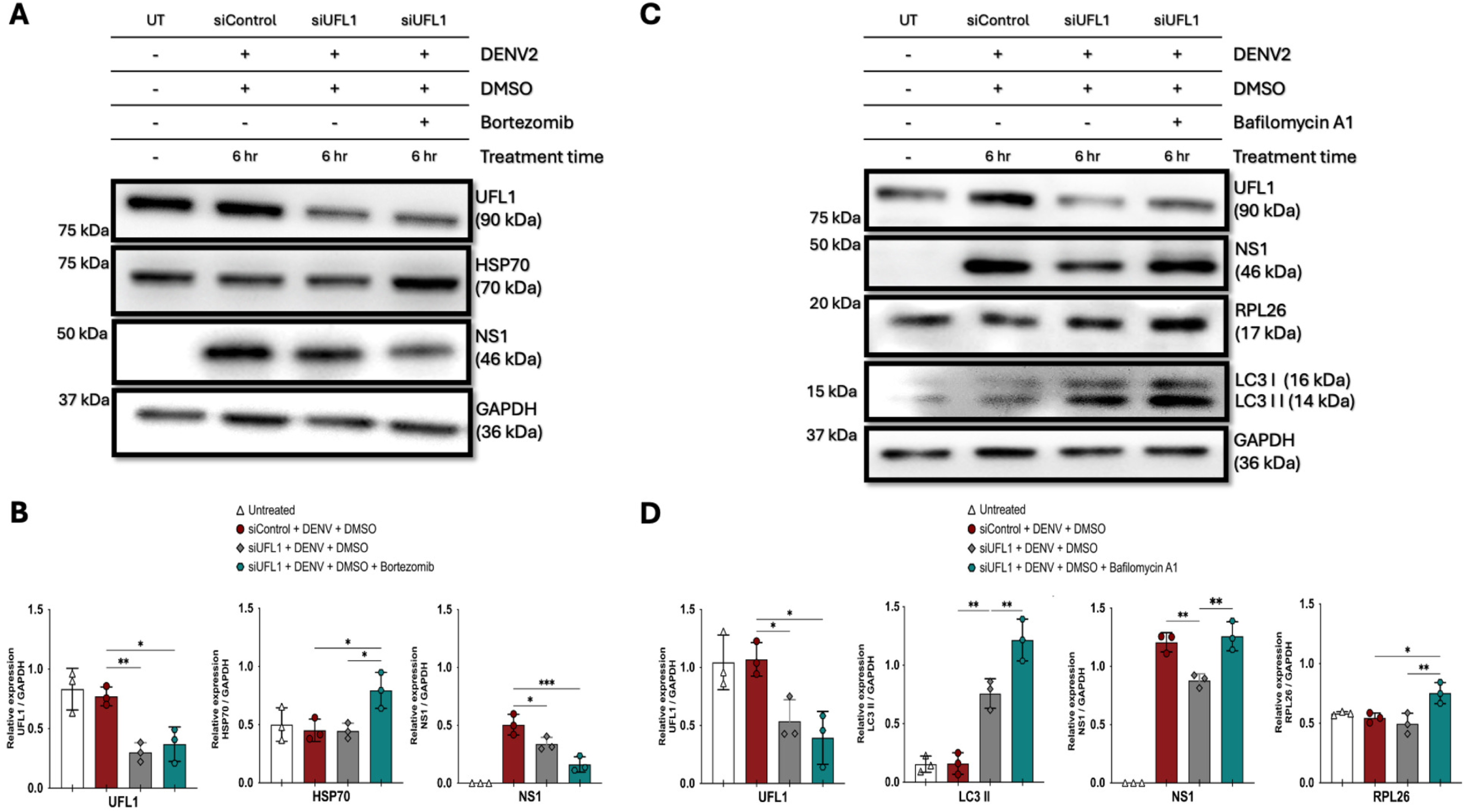
DENV NS1 degradation induced by UFL1 depletion occurs via the autophagy-lysosome pathway. (A, B) Immunoblotting and densitometric analysis (normalized to GAPDH) of HepG2 cells silenced for UFL1, infected with DENV2, and treated with Bortezomib (50 nM, 6 h) at 24 hpi, assessing UFL1, HSP70, and NS1 levels. (C, D) Western blot and densitometric analysis relative to GAPDH of infected cells treated with Bafilomycin A1 (50 nM, 6 h) at 24 hpi, evaluating UFL1, LC3-II, NS1, and RPL26. Untreated (UT) and vehicle (DMSO) controls were included. Data represent mean ±SD (*n*=3). \**p* < 0.05, \*\**p* < 0.01, \*\*\**p* < 0.001; ns, not significant (one-way ANOVA with Dunnett’s test).

Because proteasome inhibition failed to rescue NS1 stability, we next investigated whether NS1 clearance upon UFL1 depletion occurs via the autophagosome-lysosome pathway. For this, we utilized bafilomycin A1 (BafA1), a specific vacuolar H+-ATPase (V-ATPase) inhibitor that prevents lysosomal acidification, thereby leading to the accumulation of preformed autophagosomes and their cargo (58, 59). Following standard recommendations for autophagic flux monitoring (59), UFL1-depleted HepG2 cells were infected with DENV2 (MOI = 3) at 24 hpt and subsequently treated at 24 hpi with a short pulse of 50 nM BafA1 for 6 h. Controls identical to those in the bortezomib experiments were included, and the efficacy of BafA1 treatment was confirmed by assessing the accumulation of lipidated microtubule-associated protein 1 light chain 3 (LC3-II), the canonical marker of autophagic flux inhibition. Western blot analysis revealed the rescue of NS1 protein levels relative to the vehicle-treated control (siUFL1 + DENV2 + DMSO). Both efficient UFL1 depletion and BafA1-dependent LC3-II accumulation were confirmed, while cell viability was maintained (**Figure 7C, D; Supporting Figure 5B**). Additionally, RPL26 expression increased following UFL1 knockdown and BafA1 treatment (**Figure 7C, D**). Together, these results indicate that deficiency of the UFMylation system promotes NS1 degradation via the autophagosome-lysosome pathway, likely mediated by ER-phagy.

## 3 | Discussion

Like other RNA viruses, DENV hijacks the host cellular machinery, remodeling key pathways and exploiting post-translational modifications (PTMs) to optimize viral protein translation, stability, and replication (60, 61). PTMs of viral proteins have been extensively investigated, and growing evidence indicates that UFMylation plays a complex, context-dependent role in virus-cell interactions. Although UFMylation can bolster host antiviral innate immunity by promoting RIG-I signaling (62), that it acts as an essential proviral factor for members of the genus *Orthoflavivirus*. (30, 31). Likewise, recent studies have demonstrated that UFMylation promotes hepatitis B virus (HBV) infection (63). In this context, our study focuses on elucidating the functional relevance of UFMylation and ER-RQC during DENV infection, specifically examining its mechanistic relationship with the viral non-structural protein NS1 and its translocation into the ER lumen.

The temporal kinetics of RPL26 UFMylation during DENV infection indicated that while steady-state levels of mono-UFMylated RPL26 remained comparable to uninfected controls across the time course, a significant accumulation of di-UFMylated RPL26 (modified at both K134 and K132) was selectively triggered at late stages of infection (72 hpi). Current models indicate that mono-UFMylation (primarily at K134) serves as an immediate, highly reversible surveillance response to transient ribosome stalling, representing the predominant species under manageable translational stress. In contrast, the sequential modification of K132 to generate di-UFMylated RPL26 (also referred as multi- or poly-UFMylated RPL26) accumulates when translational arrest cannot be promptly resolved, likely resulting from the heavy burden imposed by viral polyprotein synthesis; thereby acting as a molecular signal to recruit downstream effectors governing selective ER-phagy (23, 26, 34, 64). Notably, in other positive-sense RNA virus infections, such as hepatitis A virus (HAV), site-specific RPL26 UFMylation is strictly required for productive viral release; however, no net changes in steady-state mono- or di-UFMylation levels are detected at 48 hpi compared to uninfected controls, a phenomenon attributed to the rapid and highly dynamic turnover of this modification (65).

This late-stage induction of RPL26 di-/poly-UFMylation concurs with the peak of the DENV2 biosynthetic cycle. While early ER stress and unfolded protein response (UPR) activation help manage initial viral protein folding via luminal chaperones such as BiP/GRP78 (10, 18), the progressive intracellular accumulation of glycosylated NS1 dimers alongside envelope glycoproteins (prM/E) imposes an escalating burden on the ER. In DENV2-infected HepG2 cells, infectious virion release reaches maximal levels at 72 hpi before plateauing (66). Reaching this biosynthetic peak imposes an acute folding burden of prM, E, and NS1 across the ER membrane and lumen, presumably increasing co-translational folding errors and Sec61 translocon stalling. Consequently, at late infection stages (72 hpi), this cumulative stress overwhelms the dynamic UFMylation/deUFMylation cycle, driving persistent RPL26 polyUFMylation that ultimately diverts unresolved ER subdomains toward lysosomal clearance via ER-phagy (34, 67).

Given that RPL26, the primary substrate of UFMylation, is positioned directly at the polypeptide exit tunnel of the 60S subunit abutting the Sec61 translocon, the robust cytoplasmic PLA signal between RPL26 and NS1 detected at 48 hpi strongly suggests that physical proximity arises during co-translational translocation and the stalling of nascent or aberrant NS1 chains at the Sec61 channel. PLA interactions between DENV NS1 and RPL26 were previously reported in mosquito cell lines (Aag2 and C6/36); however, that signal peaked earlier (24 hpi) and varied markedly between both insect lines (33), likely reflecting host-specific differences in viral translation kinetics and ER proteostasis. Extraribosomal functions have been described for RPL26 (68, 69), predominantly within the nucleus; however, the RPL26–NS1 proximity observed in our study is strictly cytoplasmic and perinuclear, consistent with ER membrane-bound ribosomes actively engaged in viral polyprotein biogenesis.

The knockdown of RPL26 via specific siRNAs significantly reduced NS1 levels and infectious viral progeny without affecting the expression of the cytosolic viral proteins NS3 and NS5 or viral genome accumulation. Previous studies have demonstrated that depleting RPL26 or mutating its UFMylation acceptor sites does not compromise cell viability or global protein synthesis (19, 44, 65). Although RPL26 harbors domains that directly interact with ribosomal RNA within the 60S subunit (70), RPL26-deficient ribosomes retain their basal translational capacity, consistent with our findings showing intact NS3 and NS5 synthesis during infection. However, the absence of RPL26 eliminates the essential acceptor substrate required to activate the ER-RQC pathway; consequently, when a nascent or aberrant polypeptide stalls and clogs the Sec61 translocon, the arrested ribosomal complex cannot be properly dissociated (71). This same phenotype was recapitulated upon RPL26 depletion in BHK-21 cells, indicating that viral proteins translocated into the ER lumen, specifically NS1 and the structural components required for virion assembly, strictly depend on the integrity of this co-translational surveillance system. Consistently, the individual knockdown of UFL1 and UFSP2, the enzymes responsible for dynamically conjugating and removing UFM1 on RPL26, respectively, mirrored this exact phenotype in HepG2 cells, impairing NS1 accumulation and virion release without altering viral genome replication or cytosolic non-structural protein synthesis (34, 65, 67). Moreover, upon UFL1 knockdown in Huh-7 cells, another human hepatocellular carcinoma line, we observed this same consistent pattern. Our results line up with recent observations by Schmidt et al. (2025), who reported that siRNA-mediated depletion of UFL1 and UFBP1 in Huh-7 cells impairs DENV2 and ZIKV viral progeny release without affecting viral RNA replication or the expression of NS3, which they used as an infection marker (30). They further demonstrated that UFL1 knockdown does not broadly affect general viral translation but specifically hampers the assembly of both intra- and extracellular viral particles (30).

The relevance of the UFMylation mechanism was further studied by expressing recombinant NS1 and the NS2B-NS3 complex individually. Perturbing UFL1-mediated UFMylation significantly reduced recombinant NS1 levels, whereas the NS2B-NS3 complex only showed a minor downward trend that did not reach statistical significance. Of note, expression of NS1 alone, unlike the NS2B-NS3 complex, was sufficient to significantly increase UFM1 conjugates corresponding to UFMylated RPL26, likely due to the accumulation of aberrant or overloaded NS1 conformers at the Sec61 translocon. Although NS3 is entirely cytosolic and does not engage the Sec61 channel to activate ER-RQC, the NS2B-NS3 complex serves as the viral serine protease responsible for processing multiple polyprotein cleavage sites and acts as an essential component of the replication complex (72, 73). Notably, NS2B is a small integral membrane protein co-translationally inserted into the ER membrane (40) that may partially rely on the UFMylation machinery; hence, the modest reduction detected in the protease complex could be associated with the membrane-anchored NS2B subunit. Supporting this notion, a recent study by Rajasekharan et al. (2026) showed that inhibiting the UFMylation cascade with the compound DKM 2-93 in ZIKV-infected cells leads to a precipitous drop in intracellular NS1 along with a reduction in NS2B, providing a plausible explanation for the slight decrease we detected upon transfecting the pNS2B3 plasmid (31). Given that NS1 is essential for virion biogenesis, its specific impairment may explain the resulting defect in particle production. It is also noteworthy that the decline in both NS1 and viral progeny is partial (17). This is likely because the UFM1-dependent quality control system selectively targets aberrant translating complexes that stall the Sec61 translocation machinery; the fraction of NS1 that is correctly translated and translocated evades this degradation pathway, functioning normally within replication complexes and supporting basal virion biogenesis.

Finally, we delineated the degradative fate of stalled NS1 complexes by evaluating the interplay between proteasome-mediated ER-RQC and lysosomal ER-phagy. In eukaryotic cells, protein clearance is primarily governed by two major degradation systems: the ubiquitin-proteasome system (UPS) and the autophagosome-lysosome pathway (74). The UPS primarily targets short-lived, soluble cytosolic proteins as well as misfolded ER proteins retrotranslocated via the ERAD (Endoplasmic Reticulum-Associated Degradation) pathway, marking them with polyubiquitin chains for degradation by the 26S proteasome (75–77). In contrast, the autophagosome-lysosome pathway sequesters large insoluble protein aggregates, macromolecular complexes, or damaged organelles within vesicles (autophagosomes) that subsequently fuse with lysosomes for degradation by acidic hydrolases.

While individual translocon stalls are resolved via LTN1-mediated proteasomal degradation, when the ER is overwhelmed by aberrant proteins, entire ER subdomains must be cleared via ER-phagy. Under such severe stress conditions, not only is RPL26 UFMylated, but also ER-resident membrane proteins such as RPN1 (a subunit of the OST complex) (67), which serve as autophagic degradation tags. Under normal infection conditions, stalling events during NS1 translocation activate the canonical ER-RQC pathway, routing aberrant NS1 for ubiquitin-proteasome degradation. Conversely, when the UFMylation pathway is impaired by UFL1 depletion, bortezomib treatment fails to rescue NS1 expression. The loss of UFL1 abrogates ER-RQC activation, leading to unresolved Sec61 clogging that hyperactivates the UPR and diverts clearance toward alternative, UFM1-independent ER-phagy pathways (11, 78). Consequently, treating UFL1-silenced, infected cells with the lysosomal inhibitor bafilomycin A1 results in a marked accumulation of both NS1 and RPL26. This indicates that, unable to resolve the translocon jams locally, the cell resorts to clearing the entire congested ER subdomain massively via ER-phagy (**Figure 8**).

**Figure 8.**
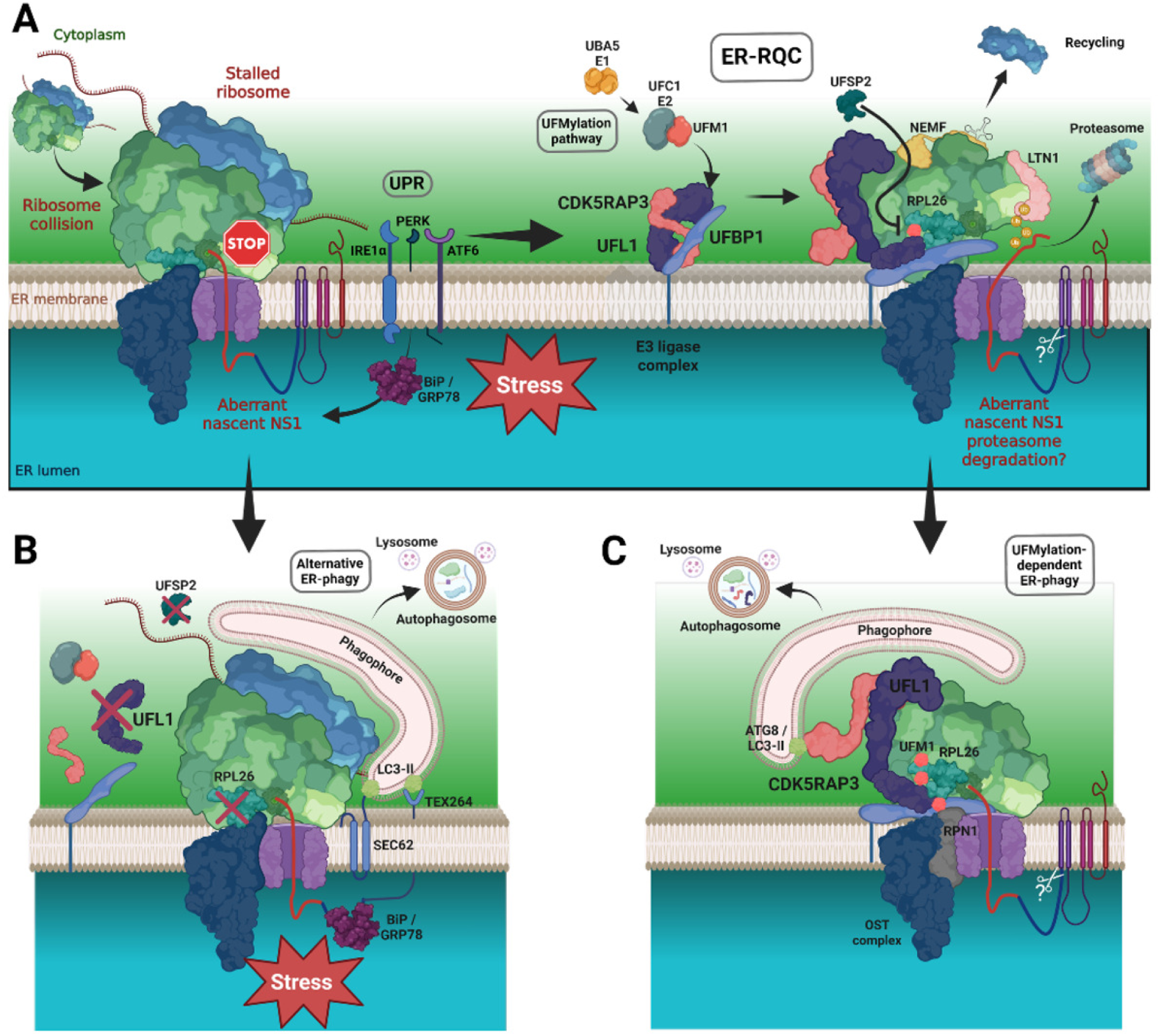
Proposed model for the selective engagement of ER-RQC and ER-phagy during DENV NS1 co-translational translocation. (A) Ribosome stalling carries the risk of ribosome collision and generates ER stress via canonical pathways (UPR). Given that this error occurs in a co-translationally translocated protein, such as NS1, the ER-RQC pathway is activated: following 40S subunit dissociation and recycling, the UFMylation E3 ligase complex receives UFM1 and conjugates it onto the RPL26 protein of the 60S subunit. Binding of this E3 complex prevents premature de-UFMylation by UFSP2 and facilitates the recruitment of NEMF and the E3 ligase LTN1 to ubiquitinate the aberrant nascent NS1, directing it toward potential proteasomal degradation and allowing the recycling of cellular components. (B) In the absence of essential UFMylation components (UFL1, RPL26, or UFSP2), ER-RQC cannot exert its function. In a compensatory manner, alternative receptors (such as SEC62 or TEX264) likely activate ER-phagy via LC3-II recruitment, targeting the obstructed ER membrane section and its stalled components (including NS1) into autophagosomes for lysosomal degradation. (C) When ER-RQC fails to resolve the stalled system, the UFMylation-dependent ER-phagy pathway is activated, wherein both RPL26 and ribophorin-1 (RPN1, a subunit of the OST complex) mark the region for ER-phagy. CDK5RAP3, a component of the UFM1 E3 ligase complex, interacts with LC3-II/ATG8 to recruit the autophagy machinery and promote autophagosome formation around the affected ER region for subsequent lysosomal degradation. Created in BioRender. Gutierrez Escolano, A. L. (2027) https://BioRender.com/xpbxxyn.

One limitation of our study is that only DENV2 was used, yet results obtained in 3 different cell lines suggest that a functional UFMylation system is strictly required for the proper activation of the ER-RQC pathway and, consequently, is essential for establishing a viable DENV infection. This requirement is particularly critical for the handling of co-translationally translocated viral proteins, highlighting NS1 as a primary driver of this dependency.

## 4 | Materials and Methods

### 4.1 Cell culture and viral propagation

The human hepatocellular carcinoma cell lines HepG2 (ATCC, Cat. #HB-8065) and Huh-7 (Cytion, Cat. #300156) were maintained at 37 °C with 5% CO_2_ in Dulbecco’s Modified Eagle Medium (DMEM; Gibco, Cat. #31600-034) supplemented with 10% fetal bovine serum (FBS; Biowest, Cat. #S1620-500) and 100 U/mL penicillin-streptomycin (Biowest, Cat. #L0022). Cells from passages 5 to 25 were used for all experimental procedures. The baby hamster kidney fibroblast cell line BHK-21 (ATCC® CCL-10™) was cultured at 37 °C with 5% CO_2_ in Minimum Essential Medium (MEM; Gibco, Cat. #41500-034) supplemented with 5% FBS and 100 U/mL penicillin-streptomycin.

Dengue virus serotype 2 (DENV2, New Guinea C strain) was kindly provided by Dr. Mauricio Vázquez (Laboratory of Arboviruses and Hemorrhagic Viruses, InDRE, Mexico). The viral stock was initially propagated in suckling mouse brains (ICR; CD-1) provided by the Unit of Production and Experimentation of Laboratory Animals (UPEAL-CINVESTAV) and handled according to institutional bioethics guidelines. Subsequently, DENV2 was propagated in C6/36 cells (ATCC, Cat. #CRL-1660) for five days at 28 °C with 5% CO_2_ in MEM supplemented with 5% FBS. Viral titers were determined by plaque-forming assay in BHK-21 cells. For experimental infections, HepG2, BHK-21, or Huh-7 cells were infected at a MOI of 3 and harvested between 24 and 72 hpi.

### 4.2 Immunofluorescence and confocal microscopy assays

Monolayers of HepG2 cells (2×10^5^ cells/well) or BHK-21 cells (1.5 ×10^5^ cells/well) grown on glass coverslips in 24-well plates were infected with DENV2 at an MOI of 3. At 24 or 48 hpi, cells were fixed with 4% paraformaldehyde and permeabilized with 0.2% Triton X-100 for 10 min at room temperature, each step. Cells were blocked with a blocking solution (25 mg/mL glycine, 1% fish gelatin, and 10% normal serum) for 1 h at room temperature. Cells were incubated overnight at 4 °C with the following primary antibodies (1:300 dilution): rabbit anti-RPL26 (Sigma-Aldrich, Cat. #R0655), mouse pan-flavivirus anti-NS1 (Abcam, Cat. #ab214337), or mouse anti-NS3 (clone E1D8, a kind gift of Dr. Ferdinando Liprandi). Incubations with secondary antibodies, including Alexa Fluor 488-conjugated donkey anti-mouse (Abcam, Cat. #ab150065; 1:800) and Alexa Fluor 647-conjugated donkey anti-rabbit (Abcam, Cat. #ab150111; 1:800) were for 1 h at room temperature. Nuclei were counterstained with DAPI (Sigma-Aldrich, Cat. #D9542; 1:1,000). Coverslips were mounted using Vectashield mounting medium (Vector Laboratories, Cat. #H-1000). Images were acquired on a Carl Zeiss LSM 900 confocal microscope and processed with ZEISS ZEN Blue 3.5 software. Colocalization was quantified by calculating Pearson’s correlation coefficient (PCC) in at least 30 individual cells per condition using the Colocalization Studio plugin in Icy software.

### 4.3 Proximity ligation assay

To evaluate the spatial proximity between RPL26 and DENV2 proteins NS1 or NS3, in situ proximity ligation assays were conducted using the Duolink PLA Kit (Sigma-Aldrich, Cat. #DUO92202). HepG2 cells (2×10^5^ cell/well) seeded on glass coverslips in 24-well plates were infected with DENV2 at an MOI of 3. At 48 hpi, cells were fixed with ice-cold methanol, permeabilized, and blocked following the manufacturer’s instructions. Cells were incubated overnight at 4 °C with the corresponding primary antibody pairs (1:100 dilution). Duolink PLA secondary probes (anti-rabbit PLUS, Cat. #DUO92002; anti-mouse MINUS, Cat. #DUO92004) were applied for 1 h at 37 °C in a pre-warmed humid chamber. Subsequent hybridization, ligation, and rolling-circle amplification steps were executed following the manufacturer’s protocol. Nuclei were counterstained with DAPI (1:1,000), and coverslips were mounted with Vectashield. PLA puncta were quantified from maximum intensity projections in at least 30 individual cells per condition across duplicate experiments using the Spot Detector plugin in Icy software. Controls included mock-infected cells exposed to both primary antibodies, omission of primary antibodies (technical control) in infected cells, and the NS1– Sec61α interaction as a positive reference using a rabbit anti-Sec61α antibody (GeneTex, Cat. #GTX106455).

### 4.4 Ribotoxic stress and anisomycin treatments

To induce ribotoxic stress and ribosomal UFMylation, HepG2 cells (2×10^5^ cells/well) seeded in 24-well plates were treated 24 with increasing concentrations of anisomycin (ANS; Sigma-Aldrich, Cat. #A5862; 50, 100, 200, or 400 nM) or vehicle control (0.05% DMSO; Sigma-Aldrich, Cat. #472301) in fresh medium for 1 h at 37 °C. Cell viability and RPL26 UFMylation were assessed immediately after treatment.

To determine the antiviral effect of anisomycin, HepG2 cells (2×10^5^ cells/well) were infected with DENV2 (MOI = 3). Following a 2 h viral adsorption period, and the inoculum was replaced with fresh medium containing 100 nM anisomycin. Uninfected cells and infected cells maintained without ANS served as controls. At 24 hpi, cell viability, viral protein synthesis, NS1 secretion, and infectious viral yield were determined.

### 4.5 Knockdown of gene expression and plasmid transfection

HepG2 (2.5×10^5^ cells/well) or Huh-7 (1.5×10^5^ cells/well) cells were reverse-transfected in 24-well plates. Cells were transfected with 25 nM RPL26 dsiRNA (Integrated DNA Technologies, Cat. #CD.Ri.500611.13.12), 60 nM of a UFL1 siRNA pool (FlexiTube GeneSolution GS23376, Qiagen), or 50 nM of a UFSP2 siRNA pool (FlexiTube GeneSolution GS55325, Qiagen). Transfections were performed using Lipofectamine 2000 or 3000 (Thermo Fisher Scientific, Cat. #11668-019 / #L3000015; 1.2 µL/well) according to the manufacturer’s instructions. AllStars Negative Control siRNA (Qiagen, Cat. #SI03650318) was used at equimolar concentrations as a non-targeting control. Culture medium was replaced 6 h post-transfection (hpt) with fresh DMEM containing 10% FBS. Knockdown efficiency was evaluetd by Western blot at 48 hpt. For infection assays, cells were infected with DENV2 (MOI = 3) at 24 hpt. At 24 hpi, cell lysates, total RNA, and supernatants were collected to evaluate viral protein levels, intracellular viral genome concentration, infectious virion progeny, and secreted NS1.

For plasmid expression experiments, Huh-7 cells silenced for UFL1 expression were transfected with 1 µg of pDENV2-NS1 (kindly provided by Dr. Ana Fernández-Sesma, Icahn School of Medicine at Mount Sinai), pcDNA_DENV2-NS2B3_V5 (Addgene, Cat # 115906), or pEGFP-C1 control vector, using FuGENE HD Transfection Reagent (Promega, Cat. #E2311; 3 µL/well, 3:1 reagent-to-DNA ratio). Protein expression and ribosomal UFMylation were analyzed by Western blot at 24 hpt.

### 4.6 Cell viability assays

Cell viability was determined using the CellTiter 96® AQueous One Solution Cell Proliferation Assay (MTS; Promega, Cat. #G3580) or the alamarBlue™ Cell Viability Reagent (Invitrogen, Cat. #DAL1025). Assays were conducted according to the manufacturers’ protocols, with incubation periods of 2 h at 37 °C in a 5% CO₂ atmosphere. Absorbance or fluorescence was measured on an Epoch microplate reader (BioTek). Viability values were expressed as percentages relative to untreated/vehicle control cultures (set to 100%).

### 4.7 Immunoblotting

Cells were lysed in modified RIPA lysis buffer (50 mM Tris-HCl, pH 8.0, 150 mM NaCl, 0.1% NP-40, 0.5% sodium deoxycholate, and 0.1% SDS) supplemented with cOmplete™ Mini Protease Inhibitor Cocktail (Roche, Cat. #11836153001). Total protein concentration was determined using the Pierce™ BCA Protein Assay Kit (Thermo Fisher Scientific, Cat. #23227). Equal amounts of protein (20 μg) were mixed with 4x Laemmli sample buffer (250 mM Tris-HCl, pH 6.8, 40% glycerol, 8% SDS, 20% *β*-mercaptoethanol, 0.008% bromophenol blue), denatured at 95 °C for 5 min, and separated on 9%, 12%, or 13% SDS-PAGE gels.

Proteins were transferred onto 0.45 μm nitrocellulose membranes (Bio-Rad, Cat. #1620115). Membranes were blocked with 5% non-fat dry milk in TBS containing 0.1% Tween-20 (TBS-T) for 2 h at room temperature and incubated overnight at 4 °C with primary antibodies: rabbit anti-RPL26 (Sigma-Aldrich, Cat. #R0655; 1:2,000), rabbit anti-UFL1 (Abcam, Cat. #ab226216; 1:2,000), mouse anti-UFSP2 (Santa Cruz Biotechnology, Cat. #sc-376084; 1:1,000), rabbit anti-LC3B (Cell Signaling Technology, Cat. #2775; 1:1,000), mouse anti-HSP70 (Santa Cruz Biotechnology, Cat. #sc-24; 1:1,000), rabbit polyclonal anti-NS1 (in-house purified hyperimmune rabbit serum; 1:2,000), rabbit anti-NS3 (GeneTex, Cat. #GTX124252; 1:5,000), rabbit anti-NS5 (GeneTex, Cat. #GTX124253; 1:5,000), and rabbit anti-UFM1 (Abcam, Cat. #ab109305; 1:2,000). Loading controls included rabbit anti *β*-actin (GeneTex, Cat. #GTX637675; 1:7,000) and mouse anti-GAPDH (Santa Cruz Biotechnology, Cat. #sc-47724; 1:14,000).

After washing four times with TBS-T, membranes were incubated for 1 h at room temperature with horseradish peroxidase (HRP)-conjugated secondary antibodies: goat anti-mouse IgG-HRP (Jackson ImmunoResearch, Cat. #115-035-003; 1:10,000) or goat anti-rabbit IgG-HRP (GeneTex, Cat. #GTX118577; 1:10,000). Chemiluminescent signals were developed using Clarity™ Western ECL Substrate (Bio-Rad, Cat. #1705060), acquired on a Newton 7.0 imaging system (Vilber), and quantified by densitometry using ImageJ software.

### 4.8 Viral plaque-forming assay

Released infectious viral particles were determined by plaque assay on BHK-21 cells. Confluent BHK-21 monolayers (80–90%) grown in 24-well plates were incubated in duplicate with 0.2 mL of ten-fold serial dilutions of cell-free culture supernatants prepared in serum-free MEM. Following a 2h adsorption period at 37 °C, the inoculum was aspirated, and cells were overlaid with 500 µL of MEM containing 2.5% FBS and 2.5% carboxymethylcellulose. Plates were incubated for 5 days at 37 °C with 5% CO_2_. Monolayers were then fixed and stained with an aqueous solution containing 0.1% crystal violet, 20% ethanol, and 1% formaldehyde for 30 min at room temperature. Viral titers were expressed as plaque-forming units per milliliter (PFU/mL).

### 4.9 Extracellular NS1 quantification by sandwich ELISA

Extracellular NS1 protein levels in culture supernatants were quantified using an in-house sandwich ELISA. High-binding 96-well microplates (Corning, Cat. #3590) were coated with 5 µg of purified rabbit polyclonal anti-NS1 in 0.1 M carbonate/bicarbonate buffer (pH 9.6) overnight at 4 °C. Plates were washed four times with PBS containing 0.05% Tween-20 (PBS-T) and blocked with 1% BSA in PBS for 1 h at room temperature. Supernatants diluted 1:10 in assay buffer (PBS, 0.05% Tween-20, 0.1% BSA) were added in triplicate and incubated for 2 h. Wells were incubated with biotinylated mouse anti-NS1 monoclonal antibody (clone 7E11; 1:4,000) for 2h, followed by streptavidin-HRP (Thermo Fisher Scientific, Cat. #21126; 1:8,000) for 1h at room temperature. The reaction was visualized with 2,2′-azino-bis (3-ethylbenzothiazoline-6-sulfonic acid) (ABTS; Sigma-Aldrich, Cat. #A1888) in the presence of 0.03% H_2_O_2_ for 30 min in the dark. Optical density was measured at 405 nm (corrected at 650 nm) using an Epoch microplate reader (BioTek). NS1 concentrations were interpolated from a standard curve generated using recombinant DENV2 NS1 protein (R&D Systems, Cat. #9439-DG-100; range: 0–100 ng/mL).

### 4.10 Reverse transcription quantitative PCR (RT-qPCR)

Total RNA was extracted from HepG2 cells using TRIzol reagent (Thermo Fisher Scientific, Cat. #15596026) followed by chloroform extraction and isopropanol precipitation. RNA pellets were washed with 75% ice-cold ethanol, air-dried, and resuspended in 20 *μ*L of nuclease-free water (Invitrogen, Cat. #AM9938). RNA concentration and purity were measured using an Epoch microplate reader (BioTek).

One-step RT-qPCR was conducted using the qPCRBIO SyGreen® 1-Step Hi-ROX Kit (PCR Biosystems, Cat. #PB25.12-01). Reactions (10 *μ*L final volume) contained 5 *μ*L of 2 × qPCRBIO SyGreen® 1-Step Mix, 0.5 *μ*L of each primer (10 *μ*M stock) and 500 ng of input total RNA. Amplification was performed on an Eco Real-Time PCR System (Illumina) using the following cycling profile: reverse transcription at 50 °C for 2 min, initial denaturation at 95 °C for 10 min, followed by 35 cycles of 95 °C for 10 s and 60 °C for 30 s. Primers targeting a 151 bp amplicon within the DENV2 capsid gene were: forward 5′-CAATATGCTGAAACGCGAGA-3′ and reverse 5′-TGCTGTTGGTGGGATTGTTA-3′. For absolute quantification, viral genome copy numbers were determined by interpolating Ct values onto a standard curve generated from ten-fold serial dilutions (10^7^ to 10^3^ copies) of a plasmid bearing the 151 bp capsid insert (NCBI RefSeq: NC_001474.2), with data expressed as viral genome copies per *μ*g of total RNA. Where indicated, relative RNA expression was normalized to GAPDH mRNA (forward 5′-CTCTGATTTGGTCGTATTGG-3′ and reverse 5′-TTGAATCTGTGAAGACGGGCA-3′) and calculated using the 2^—ΔΔCt^ method (fold change).

### 4.11 Pharmacological inhibition with bortezomib and bafilomycin A1

To evaluate the degradation pathway of DENV2 NS1 under UFL1-depleted conditions, HepG2 cells (2 × 10^5^ cells/well) were transfected with siUFL1 or siControl as described in Section 4.5. At 24 hpt, cells were infected with DENV2 at an MOI of 3. At 24 hpi, culture medium was replaced with fresh medium containing 50 nM bortezomib (proteasome inhibitor; LKT Laboratories, Cat. #B5871), or 50 nM bafilomycin A1 (vacuolar H^+^-ATPase/lysosome inhibitor; Sigma-Aldrich, Cat. #B1793), or vehicle control (0.05% DMSO). Cells were incubated for 6 h under standard conditions protected from light. Following treatment (at 30 hpi), cell viability was monitored in parallel cultures, and the rescue of NS1 protein accumulation along with pathway markers (HSP70, LC3-II) was analyzed by Western blot.

### 4.12 Statistical analysis

All data are presented as the mean ± standard deviation (SD) or mean ± standard error of the mean (SEM), as specified in individual figure legends, from at least three independent biological replicates (*n* ≥ 3). Differences between two experimental groups were evaluated using a two-tailed unpaired Student’s *t*-test. For comparisons involving more than two groups with a single variable, one-way analysis of variance (ANOVA) followed by Dunnett’s or Tukey’s post-hoc test was applied. For experiments evaluating two independent factors (e.g., time course vs. infection), two-way ANOVA followed by Sidak’s multiple comparisons test was conducted. A *P*-value < 0.05 was considered statistically significant (\**p* < 0.05, ** *p* < 0.01, *** *p* < 0.001, \*\*\*\**p* < 0.0001; ns = not significant). Statistical analyses and graphical representations were performed using GraphPad Prism software version 10.0.

## Supporting information

This article contains supporting information.

## Acknowledgments

The authors would like to thank Drs. Ana Lorena Gutierrez Escolano and Ana C. Alcala for valuable input and discussion of results. We acknowledge the use of AI for text grammar and style correction.

## | References

1. Paz-Bailey, G., Adams, L. E., Deen, J., Anderson, K. B., and Katzelnick, L. C. (2024) Dengue. Lancet. 403, 667–682. 10.1016/S0140-6736(23)02576-X

2. Messina, J. P., Brady, O. J., Golding, N., Kraemer, M. U. G., Wint, G. R. W., Ray, S. E., Pigott, D. M., Shearer, F. M., Johnson, K., Earl, L., Marczak, L. B., Shirude, S., Davis Weaver, N., Gilbert, M., Velayudhan, R., Jones, P., Jaenisch, T., Scott, T. W., Reiner, R. C., and Hay, S. I. (2019) The current and future global distribution and population at risk of dengue. Nat Microbiol. 4, 1508–1515. 10.1038/s41564-019-0476-8

3. Dengue (2025) WTO. [online] https://www.who.int/news-room/fact-sheets/detail/dengue-and-severe-dengue (Accessed October 21, 2026).

4. Guzman, M. G., Gubler, D. J., Izquierdo, A., Martinez, E., and Halstead, S. B. (2016) Dengue infection. Nat Rev Dis Primers. 2, 1–25. 10.1038/nrdp.2016.55

5. Barrows, N. J., Campos, R. K., Liao, K.-C., Prasanth, K. R., Soto-Acosta, R., Yeh, S.-C., Schott-Lerner, G., Pompon, J., Sessions, O. M., Bradrick, S. S., and Garcia-Blanco, M. A. (2018) Biochemistry and Molecular Biology of Flaviviruses. Chem Rev. 118, 4448–4482. 10.1021/acs.chemrev.7b00719

6. Heaton, N. S., Moshkina, N., Fenouil, R., Gardner, T. J., Aguirre, S., Shah, P. S., Zhao, N., Manganaro, L., Hultquist, J., Noel, J., Sachs, D., Hamilton, J., Leon, P. E., Chawdury, A., Tripathy, S., Melegari, C., Campisi, L., Hai, R., Metreveli, G., Gamarnik, A. V., García-Sastre, A., Greenbaum, B., Simon, V., Fernandez-Sesma, A., Krogan, N., Mulder, L. C. F., van Bakel, H., Tortorella, D., Taunton, J., Palese, P., and Marazzi, I. (2016) Limiting influenza virus, HIV and dengue virus infection by targeting viral proteostasis. Immunity. 44, 46– 58. 10.1016/j.immuni.2015.12.017

7. Marceau, C. D., Puschnik, A. S., Majzoub, K., Ooi, Y. S., Brewer, S. M., Fuchs, G., Swaminathan, K., Mata, M. A., Elias, J. E., Sarnow, P., and Carette, J. E. (2016) Genetic dissection of Flaviviridae host factors through genome-scale CRISPR screens. Nature. 535, 159–163. 10.1038/nature18631

8. Byk, L. A., and Gamarnik, A. V. (2016) Properties and Functions of the Dengue Virus Capsid Protein. Annu Rev Virol. 3, 263–281. 10.1146/annurev-virology-110615-042334

9. Neufeldt, C. J., Cortese, M., Acosta, E. G., and Bartenschlager, R. (2018) Rewiring cellular networks by members of the Flaviviridae family. Nat Rev Microbiol. 16, 125–142. 10.1038/nrmicro.2017.170

10. Yu, C.-Y., Hsu, Y.-W., Liao, C.-L., and Lin, Y.-L. (2006) Flavivirus Infection Activates the XBP1 Pathway of the Unfolded Protein Response To Cope with Endoplasmic Reticulum Stress. J Virol. 80, 11868–11880. 10.1128/JVI.00879-06

11. Walter, P., and Ron, D. (2011) The Unfolded Protein Response: From Stress Pathway to Homeostatic Regulation. Science. 334, 1081–1086. 10.1126/science.1209038

12. Blázquez, A.-B., Escribano-Romero, E., Merino-Ramos, T., Saiz, J.-C., and Martín-Acebes, M. A. (2014) Stress responses in flavivirus-infected cells: activation of unfolded protein response and autophagy. Front Microbiol. 5, 266. 10.3389/fmicb.2014.00266

13. Verhaegen, M., and Vermeire, K. (2024) The endoplasmic reticulum (ER): a crucial cellular hub in flavivirus infection and potential target site for antiviral interventions. npj Viruses. 2, 24. 10.1038/s44298-024-00031-7

14. Thepparit, C., Khakpoor, A., Khongwichit, S., Wikan, N., Fongsaran, C., Chingsuwanrote, P., Panraksa, P., and Smith, D. R. (2013) Dengue 2 infection of HepG2 liver cells results in endoplasmic reticulum stress and induction of multiple pathways of cell death. BMC Research Notes. 6, 372. 10.1186/1756-0500-6-372

15. Lee, Y.-R., Kuo, S.-H., Lin, C.-Y., Fu, P.-J., Lin, Y.-S., Yeh, T.-M., and Liu, H.-S. (2018) Dengue virus-induced ER stress is required for autophagy activation, viral replication, and pathogenesis both in vitro and in vivo. Sci Rep. 8, 489. 10.1038/s41598-017-18909-3

16. Gutsche, I., Coulibaly, F., Voss, J. E., Salmon, J., d’Alayer, J., Ermonval, M., Larquet, E., Charneau, P., Krey, T., Mégret, F., Guittet, E., Rey, F. A., and Flamand, M. (2011) Secreted dengue virus nonstructural protein NS1 is an atypical barrel-shaped high-density lipoprotein. Proc Natl Acad Sci U S A. 108, 8003–8008. 10.1073/pnas.1017338108

17. Scaturro, P., Cortese, M., Chatel-Chaix, L., Fischl, W., and Bartenschlager, R. (2015) Dengue Virus Non-structural Protein 1 Modulates Infectious Particle Production via Interaction with the Structural Proteins. PLoS Pathog. 11, e1005277. 10.1371/journal.ppat.1005277

18. Denolly, S., Guo, H., Martens, M., Płaszczyca, A., Scaturro, P., Prasad, V., Kongmanas, K., Punyadee, N., Songjaeng, A., Mairiang, D., Pichlmair, A., Avirutnan, P., and Bartenschlager, R. (2023) Dengue virus NS1 secretion is regulated via importin-subunit β1 controlling expression of the chaperone GRp78 and targeted by the clinical drug ivermectin. mBio. 10.1128/mbio.01441-23. https://doi.org/10.1128/mbio.01441-23

19. Wang, L., Xu, Y., Rogers, H., Saidi, L., Noguchi, C. T., Li, H., Yewdell, J. W., Guydosh, N. R., and Ye, Y. (2020) UFMylation of RPL26 links translocation-associated quality control to endoplasmic reticulum protein homeostasis. Cell Res. 30, 5–20. 10.1038/s41422-019-0236-6

20. Komatsu, M., and Mao, G. (2025) UFM1 at the endoplasmic reticulum: linking ER stress, ribosome quality control, and ER-phagy. Essays Biochem. 69, 281– 290. 10.1042/EBC20253054

21. Phillips, B. P., and Miller, E. A. (2020) Ribosome-associated quality control of membrane proteins at the endoplasmic reticulum. J Cell Sci. 133, jcs251983. 10.1242/jcs.251983

22. Ishimura, R., El-Gowily, A. H., Noshiro, D., Komatsu-Hirota, S., Ono, Y., Shindo, M., Hatta, T., Abe, M., Uemura, T., Lee-Okada, H.-C., Mohamed, T. M., Yokomizo, T., Ueno, T., Sakimura, K., Natsume, T., Sorimachi, H., Inada, T., Waguri, S., Noda, N. N., and Komatsu, M. (2022) The UFM1 system regulates ER-phagy through the ufmylation of CYB5R3. Nat Commun. 13, 7857. 10.1038/s41467-022-35501-0

23. Millrine, D., Peter, J. J., and Kulathu, Y. (2023) A guide to UFMylation, an emerging posttranslational modification. FEBS J. 290, 5040–5056. 10.1111/febs.16730

24. Wu, C. C.-C., Peterson, A., Zinshteyn, B., Regot, S., and Green, R. (2020) Ribosome collisions trigger general stress responses to regulate cell fate. Cell. 182, 404–416.e14. 10.1016/j.cell.2020.06.006

25. DaRosa, P. A., Penchev, I., Gumbin, S. C., Scavone, F., Wąchalska, M., Paulo, J. A., Ordureau, A., Peter, J. J., Kulathu, Y., Harper, J. W., Becker, T., Beckmann, R., and Kopito, R. R. (2024) UFM1 E3 ligase promotes recycling of 60S ribosomal subunits from the ER. Nature. 627, 445–452. 10.1038/s41586-024-07073-0

26. Makhlouf, L., Peter, J. J., Magnussen, H. M., Thakur, R., Millrine, D., Minshull, T. C., Harrison, G., Varghese, J., Lamoliatte, F., Foglizzo, M., Macartney, T., Calabrese, A. N., Zeqiraj, E., and Kulathu, Y. (2024) The UFM1 E3 ligase recognizes and releases 60S ribosomes from ER translocons. Nature. 627, 437–444. 10.1038/s41586-024-07093-w

27. Huang, Y., Hashimoto, S., Ito, S., Kikuguchi, C., Hoshi, M., Yamaguchi, K., Furukawa, Y., Suzuki, T., and Inada, T. (2026) Crosstalk between the ribosome quality control-associated E3 ubiquitin ligases LTN1 and RNF10. FEBS Lett. 600, 1073–1087. 10.1002/1873-3468.70230

28. Banerjee, S., Varga, J. K., Kumar, M., Zoltsman, G., Rotem-Bamberger, S., Cohen-Kfir, E., Isupov, M. N., Rosenzweig, R., Schueler-Furman, O., and Wiener, R. (2023) Structural study of UFL1-UFC1 interaction uncovers the role of UFL1 N-terminal helix in ufmylation. EMBO Rep. 24, e56920. 10.15252/embr.202356920

29. Inada, T. (2026) Ribosome-associated quality control and related mechanisms. Nat Struct Mol Biol. 33, 394–407. 10.1038/s41594-026-01771-1

30. Schmidt, H. M., Sorensen, G. C., Lanahan, M. R., Bland, K. M., Aufgebauer, C. J., Park, M., Grabowski, J., and Horner, S. M. (2025) UFMylation promotes orthoflavivirus infectious particle production. J Virol. 10.1128/jvi.00654-25. https://doi.org/10.1128/jvi.00654-25

31. Rajasekharan, S., Barragan Torres, V. A., Pinheiro Gomes, Y. C., Wilken, L., Overhoff, K., Lin, Y.-C., Patten, S. A., Watanabe, S., Chatel-Chaix, L., and Scaturro, P. (2026) A genus-wide interaction atlas across NS4B orthologues identifies a conserved role for UFMylation in orthoflavivirus replication. Nat Commun. 17, 2489. 10.1038/s41467-026-70437-9

32. Cervantes-Salazar, M., Angel-Ambrocio, A. H., Soto-Acosta, R., Bautista-Carbajal, P., Hurtado-Monzon, A. M., Alcaraz-Estrada, S. L., Ludert, J. E., and Del Angel, R. M. (2015) Dengue virus NS1 protein interacts with the ribosomal protein RPL18: This interaction is required for viral translation and replication in Huh-7 cells. Virology. 484, 113–126. 10.1016/j.virol.2015.05.017

33. Caraballo, G. I., Rosales, R., Viettri, M., Castillo, J. M., Cruz, R., Ding, S., Greenberg, H. B., and Ludert, J. E. (2022) The Dengue Virus Nonstructural Protein 1 (NS1) Interacts with the Putative Epigenetic Regulator DIDO1 to Promote Flavivirus Replication in Mosquito Cells. J Virol. 10.1128/jvi.00704-22. https://doi.org/10.1128/jvi.00704-22

34. Walczak, C. P., Leto, D. E., Zhang, L., Riepe, C., Muller, R. Y., DaRosa, P. A., Ingolia, N. T., Elias, J. E., and Kopito, R. R. (2019) Ribosomal protein RPL26 is the principal target of UFMylation. Proc Natl Acad Sci USA. 116, 1299– 1308. 10.1073/pnas.1816202116

35. Garreau de Loubresse, N., Prokhorova, I., Holtkamp, W., Rodnina, M. V., Yusupova, G., and Yusupov, M. (2014) Structural basis for the inhibition of the eukaryotic ribosome. Nature. 513, 517–522. 10.1038/nature13737

36. Quintana, V. M., Selisko, B., Brunetti, J. E., Eydoux, C., Guillemot, J. C., Canard, B., Damonte, E. B., Julander, J. G., and Castilla, V. (2020) Antiviral activity of the natural alkaloid anisomycin against dengue and Zika viruses. Antiviral Research. 176, 104749. 10.1016/j.antiviral.2020.104749

37. Vind, A. C., Snieckute, G., Blasius, M., Tiedje, C., Krogh, N., Bekker-Jensen, D. B., Andersen, K. L., Nordgaard, C., Tollenaere, M. A. X., Lund, A. H., Olsen, J. V., Nielsen, H., and Bekker-Jensen, S. (2020) ZAKα Recognizes Stalled Ribosomes through Partially Redundant Sensor Domains. Molecular Cell. 78, 700–713.e7. 10.1016/j.molcel.2020.03.021

38. Reid, D. W., Campos, R. K., Child, J. R., Zheng, T., Chan, K. W. K., Bradrick, S. S., Vasudevan, S. G., Garcia-Blanco, M. A., and Nicchitta, C. V. (2018) Dengue Virus Selectively Annexes Endoplasmic Reticulum-Associated Translation Machinery as a Strategy for Co-opting Host Cell Protein Synthesis. J Virol. 92, e01766–17. 10.1128/JVI.01766-17

39. Barrows, N. J., Anglero-Rodriguez, Y., Kim, B., Jamison, S. F., Le Sommer, C., McGee, C. E., Pearson, J. L., Dimopoulos, G., Ascano, M., Bradrick, S. S., and Garcia-Blanco, M. A. (2019) Dual roles for the ER membrane protein complex in flavivirus infection: viral entry and protein biogenesis. Sci Rep. 9, 9711. 10.1038/s41598-019-45910-9

40. Zhang, R., Miner, J. J., Gorman, M. J., Rausch, K., Ramage, H., White, J. P., Zuiani, A., Zhang, P., Fernandez, E., Zhang, Q., Dowd, K. A., Pierson, T. C., Cherry, S., and Diamond, M. S. (2016) A CRISPR screen defines a signal peptide processing pathway required by flaviviruses. Nature. 535, 164–168. 10.1038/nature18625

41. Shah, P. S., Link, N., Jang, G. M., Sharp, P. P., Zhu, T., Swaney, D. L., Johnson, J. R., Von Dollen, J., Ramage, H. R., Satkamp, L., Newton, B., Hüttenhain, R., Petit, M. J., Baum, T., Everitt, A., Laufman, O., Tassetto, M., Shales, M., Stevenson, E., Iglesias, G. N., Shokat, L., Tripathi, S., Balasubramaniam, V., Webb, L. G., Aguirre, S., Willsey, A. J., Garcia-Sastre, A., Pollard, K. S., Cherry, S., Gamarnik, A. V., Marazzi, I., Taunton, J., Fernandez-Sesma, A., Bellen, H. J., Andino, R., and Krogan, N. J. (2018) Comparative Flavivirus-Host Protein Interaction Mapping Reveals Mechanisms of Dengue and Zika Virus Pathogenesis. Cell. 175, 1931–1945.e18. 10.1016/j.cell.2018.11.028

42. Hafirassou, M. L., Meertens, L., Umaña-Diaz, C., Labeau, A., Dejarnac, O., Bonnet-Madin, L., Kümmerer, B. M., Delaugerre, C., Roingeard, P., Vidalain, P.-O., and Amara, A. (2017) A Global Interactome Map of the Dengue Virus NS1 Identifies Virus Restriction and Dependency Host Factors. Cell Reports. 21, 3900–3913. 10.1016/j.celrep.2017.11.094

43. Verhaegen, M., Croonenborghs, M., Sorout, N., Sartori, A., Provinciael, B., Meyen, E., Stroobants, J., Hermans, R., Jacquemyn, M., Daelemans, D., Rosales-Rosas, A. L., Delang, L., Maes, P., Hartmann, E., Helms, V., and Vermeire, K. (2025) Sec61 translocon inhibitor flavitransin blocks selectively dengue virus polyprotein insertion in the ER with pan-orthoflavivirus antiviral potency. Cell Reports. 44, 116642. 10.1016/j.celrep.2025.116642

44. Li, C., Ge, M., Yin, Y., Luo, M., and Chen, D. (2012) Silencing expression of ribosomal protein L26 and L29 by RNA interfering inhibits proliferation of human pancreatic cancer PANC-1 cells. Mol Cell Biochem. 370, 127–139. 10.1007/s11010-012-1404-x

45. Millrine, D., Cummings, T., Matthews, S. P., Peter, J. J., Magnussen, H. M., Lange, S. M., Macartney, T., Lamoliatte, F., Knebel, A., and Kulathu, Y. (2022) Human UFSP1 is an active protease that regulates UFM1 maturation and UFMylation. Cell Reports. 40, 111168. 10.1016/j.celrep.2022.111168

46. Falgout, B., and Markoff, L. (1995) Evidence that flavivirus NS1-NS2A cleavage is mediated by a membrane-bound host protease in the endoplasmic reticulum. Journal of Virology. 69, 7232–7243. 10.1128/jvi.69.11.7232-7243.1995

47. Alcon-LePoder, S., Drouet, M.-T., Roux, P., Frenkiel, M.-P., Arborio, M., Durand-Schneider, A.-M., Maurice, M., Le Blanc, I., Gruenberg, J., and Flamand, M. (2005) The secreted form of dengue virus nonstructural protein NS1 is endocytosed by hepatocytes and accumulates in late endosomes: implications for viral infectivity. J Virol. 79, 11403–11411. 10.1128/JVI.79.17.11403-11411.2005

48. Wang, T., Larcher, L. M., Ma, L., and Veedu, R. N. (2018) Systematic Screening of Commonly Used Commercial Transfection Reagents towards Efficient Transfection of Single-Stranded Oligonucleotides. Molecules. 23, 2564. 10.3390/molecules23102564

49. Vlach, M., Coppens-Exandier, H., Jamin, A., Berchel, M., Scaviner, J., Chesné, C., Montier, T., Jaffrès, P.-A., Corlu, A., and Loyer, P. (2022) Liposome-Mediated Gene Transfer in Differentiated HepaRG^TM^ Cells: Expression of Liver Specific Functions and Application to the Cytochrome P450 2D6 Expression. Cells. 11, 3904. 10.3390/cells11233904

50. Groll, M., Berkers, C. R., Ploegh, H. L., and Ovaa, H. (2006) Crystal structure of the boronic acid-based proteasome inhibitor bortezomib in complex with the yeast 20S proteasome. Structure. 14, 451–456. 10.1016/j.str.2005.11.019

51. Manasanch, E. E., and Orlowski, R. Z. (2017) Proteasome inhibitors in cancer therapy. Nat Rev Clin Oncol. 14, 417–433. 10.1038/nrclinonc.2016.206

52. Lightcap, E. S., McCormack, T. A., Pien, C. S., Chau, V., Adams, J., and Elliott, P. J. (2000) Proteasome inhibition measurements: clinical application. Clin Chem. 46, 673–683.

53. Luker, G. D., Pica, C. M., Song, J., Luker, K. E., and Piwnica-Worms, D. (2003) Imaging 26S proteasome activity and inhibition in living mice. Nat Med. 9, 969–973. 10.1038/nm894

54. Fribley, A., Zeng, Q., and Wang, C.-Y. (2004) Proteasome Inhibitor PS-341 Induces Apoptosis through Induction of Endoplasmic Reticulum Stress-Reactive Oxygen Species in Head and Neck Squamous Cell Carcinoma Cells. Mol Cell Biol. 24, 9695–9704. 10.1128/MCB.24.22.9695-9704.2004

55. Calvaruso, G., Giuliano, M., Portanova, P., De Blasio, A., Vento, R., and Tesoriere, G. (2006) Bortezomib induces in HepG2 cells IκBα degradation mediated by caspase-8. Mol Cell Biochem. 287, 13–19. 10.1007/s11010-005-9016-3

56. Ci, Y., Yao, B., Yue, K., Yang, Y., Xu, C., Li, D., Qin, C.-F., and Shi, L. (2023) Bortezomib inhibits ZIKV/DENV by interfering with viral polyprotein cleavage via the ERAD pathway. Cell Chemical Biology. 30, 527–539.e5. 10.1016/j.chembiol.2022.10.003

57. Mitsiades, N., Mitsiades, C. S., Poulaki, V., Chauhan, D., Fanourakis, G., Gu, X., Bailey, C., Joseph, M., Libermann, T. A., Treon, S. P., Munshi, N. C., Richardson, P. G., Hideshima, T., and Anderson, K. C. (2002) Molecular sequelae of proteasome inhibition in human multiple myeloma cells. Proc Natl Acad Sci U S A. 99, 14374–14379. 10.1073/pnas.202445099

58. Yoshimori, T., Yamamoto, A., Moriyama, Y., Futai, M., and Tashiro, Y. (1991) Bafilomycin A1, a specific inhibitor of vacuolar-type H(+)-ATPase, inhibits acidification and protein degradation in lysosomes of cultured cells. J Biol Chem. 266, 17707–17712.

59. Klionsky, D. J., Abdel-Aziz, A. K., Abdelfatah, S., Abdellatif, M., Abdoli, A., Abel, S., et al. (2021) Guidelines for the use and interpretation of assays for monitoring autophagy (4th edition)1. Autophagy. 17, 1–382. 10.1080/15548627.2020.1797280

60. Kumar, R., Mehta, D., Mishra, N., Nayak, D., and Sunil, S. (2020) Role of Host-Mediated Post-Translational Modifications (PTMs) in RNA Virus Pathogenesis. Int J Mol Sci. 22, 323. 10.3390/ijms22010323

61. Boytz, R., and Laurent-Rolle, M. (2024) Balancing acts: The posttranslational modification tightrope of flavivirus replication. PLoS Pathog. 20, e1012626. 10.1371/journal.ppat.1012626

62. Snider, D. L., Park, M., Murphy, K. A., Beachboard, D. C., and Horner, S. M. (2022) Signaling from the RNA sensor RIG-I is regulated by ufmylation. Proc Natl Acad Sci U S A. 119, e2119531119. 10.1073/pnas.2119531119

63. Wu, S., Huang, Y., Xu, J., Li, J., Lin, X., Lin, X., and Lin, X. (2026) UFMylation of SHBs increases protein stability by antagonizing ubiquitination and promotes virion production. J Virol. 100, e01034–26. 10.1128/jvi.01034-26

64. Banerjee, S., Kumar, M., and Wiener, R. (2020) Decrypting UFMylation: How Proteins Are Modified with UFM1. Biomolecules. 10, 1442. 10.3390/biom10101442

65. Kulsuptrakul, J., Wang, R., Meyers, N. L., Ott, M., and Puschnik, A. S. (2021) A genome-wide CRISPR screen identifies UFMylation and TRAMP-like complexes as host factors required for hepatitis A virus infection. Cell Reports. 34, 108859. 10.1016/j.celrep.2021.108859

66. Thepparit, C., Phoolcharoen, W., Suksanpaisan, L., and Smith, D. R. (2004) Internalization and Propagation of the Dengue Virus in Human Hepatoma (HepG2) Cells. Intervirology. 47, 78–86. 10.1159/000077830

67. Liang, J. R., Lingeman, E., Luong, T., Ahmed, S., Muhar, M., Nguyen, T., Olzmann, J. A., and Corn, J. E. (2020) A Genome-wide ER-phagy Screen Highlights Key Roles of Mitochondrial Metabolism and ER-Resident UFMylation. Cell. 180, 1160–1177.e20. 10.1016/j.cell.2020.02.017

68. Zhang, Y., Wang, J., Yuan, Y., Zhang, W., Guan, W., Wu, Z., Jin, C., Chen, H., Zhang, L., Yang, X., and He, F. (2010) Negative regulation of HDM2 to attenuate p53 degradation by ribosomal protein L26. Nucleic Acids Research. 38, 6544–6554. 10.1093/nar/gkq536

69. Zhang, M., Zhang, J., Yan, W., and Chen, X. (2016) p73 expression is regulated by ribosomal protein RPL26 through mRNA translation and protein stability. Oncotarget. 7, 78255–78268. 10.18632/oncotarget.13126

70. Anger, A. M., Armache, J.-P., Berninghausen, O., Habeck, M., Subklewe, M., Wilson, D. N., and Beckmann, R. (2013) Structures of the human and Drosophila 80S ribosome. Nature. 497, 80–85. 10.1038/nature12104

71. Komatsu, M., Noda, N. N., and Inada, T. (2026) The mechanistic basis and cellular functions of UFMylation. Nat Rev Mol Cell Biol. 27, 419–432. 10.1038/s41580-025-00944-y

72. Yusof, R., Clum, S., Wetzel, M., Murthy, H. M. K., and Padmanabhan, R. (2000) Purified NS2B/NS3 Serine Protease of Dengue Virus Type 2 Exhibits Cofactor NS2B Dependence for Cleavage of Substrates with Dibasic Amino Acids *in Vitro*\*. Journal of Biological Chemistry. 275, 9963–9969. 10.1074/jbc.275.14.9963

73. Erbel, P., Schiering, N., D’Arcy, A., Renatus, M., Kroemer, M., Lim, S. P., Yin, Z., Keller, T. H., Vasudevan, S. G., and Hommel, U. (2006) Structural basis for the activation of flaviviral NS3 proteases from dengue and West Nile virus. Nat Struct Mol Biol. 13, 372–373. 10.1038/nsmb1073

74. Dikic, I. (2026) The ubiquitin-proteasome system and autophagy as guardians of the cellular proteome. FEBS Letters. 600, 1829–1841. 10.1002/1873-3468.70371

75. Ruggiano, A., Foresti, O., and Carvalho, P. (2014) ER-associated degradation: Protein quality control and beyond. J Cell Biol. 204, 869–879. 10.1083/jcb.201312042

76. Bard, J. A. M., Goodall, E. A., Greene, E. R., Jonsson, E., Dong, K. C., and Martin, A. (2018) Structure and Function of the 26S Proteasome. Annu Rev Biochem. 87, 697–724. 10.1146/annurev-biochem-062917-011931

77. Pohl, C., and Dikic, I. (2019) Cellular quality control by the ubiquitin-proteasome system and autophagy. Science. 366, 818–822. 10.1126/science.aax3769

78. Khaminets, A., Heinrich, T., Mari, M., Grumati, P., Huebner, A. K., Akutsu, M., Liebmann, L., Stolz, A., Nietzsche, S., Koch, N., Mauthe, M., Katona, I., Qualmann, B., Weis, J., Reggiori, F., Kurth, I., Hübner, C. A., and Dikic, I. (2015) Regulation of endoplasmic reticulum turnover by selective autophagy. Nature. 522, 354–358. 10.1038/nature14498

